# Temporal regulation of circulating hepatokines and liver-derived small extracellular vesicle cargo identified by comparative proteomics

**DOI:** 10.64898/2026.12.11.773379

**Authors:** Christopher Litwin, Ioannis Tsialtas, Qing Zhang, Guillem Estrada Cera, Yiqun Wang, Stella Gonzalez, Wenjun Z. Martini, Elizabeth V. Wasmuth, Jacob G. Smith, Kevin B. Koronowski

## Abstract

Despite extensive temporal regulation of liver physiology, the day–night dynamics of liver secreted proteins, which drive various hepatic endocrine functions, are not well defined. Here, we leveraged time-of-day-resolved proteomics to identify temporal regulation of classically secreted circulating hepatokines and liver-derived small extracellular vesicle (sEV) cargo, finding in live mice an active phase, hepatic clock-dependent enrichment of hepatokines involved in lipid metabolism and protease inhibition. Loss of hepatic *Bmal1* remodeled a subset of sEV cargo proteins tied to clock-controlled metabolic activities of the liver, and canonical components of the molecular clock were identified as temporally regulated sEV cargo proteins. Integrative analysis of hepatokine mRNA, protein, and secretion revealed multiple temporal patterns across regulatory layers, and additional analyses revealed sexually dimorphic hepatic secreted protein functions. Notably, many temporal mouse hepatokines exhibit corresponding diurnal rhythmicity in human plasma and are clinical biomarkers or developing therapeutic targets in metabolic disease. Together, these findings establish a temporal proteomic resource for investigating the regulation of hepatic protein secretion and its implications for metabolic physiology and disease.

**Highlights:**

- Hepatic *Bmal1* coordinates an active phase circulating hepatokine signature involved in lipoprotein metabolism and proteolytic pathways
- Hepatic *Bmal1* regulates a subset of liver-derived small extracellular vesicle cargo proteins, extending temporal control of metabolism to sEV-mediated signaling
- Canonical clock proteins are themselves temporally regulated sEV cargo in liver- and hepatocyte-derived sEVs
- Identification of nine temporal hepatokines that are also rhythmic in human plasma and are clinical biomarkers or emerging therapeutic targets

## Introduction

The blood is a major route of interorgan communication, wherein secreted proteins mediate endocrine signaling coordinating systemic physiology^1^. Beyond its role as a metabolic hub, the liver is a central endocrine organ and protein-synthesis factory, secreting 85-90% of the circulating plasma proteome by mass^2,3^. Liver secreted proteins, termed hepatokines, regulate systemic metabolism and have become important biomarkers and therapeutic targets in metabolic disease^4^. A major endocrine function of the liver is to coordinate metabolic homeostasis in response to circadian cues and fluctuating daily availability, in concert with the central nervous system and other peripheral tissues^5^. These processes are also sexually dimorphic, yet how circadian timing and sex influence hepatic protein secretion remains poorly defined.

Protein secretion occurs through several mechanisms. The classical secretory pathway leverages COPII-vesicle transport through the ER and Golgi networks to send signal peptide-containing protein cargos to their extracellular destinations^6^. Unconventional protein secretion encompasses mechanisms that bypass the classical ER–Golgi secretory pathway, including the release of various proteins as cargo within small extracellular vesicles (sEVs). Prior reports have revealed dynamic regulation along these pathways, showing that the vesicle sorting apparatus responds to nutrient availability or excess^7,8^, that classical hepatic protein secretion aligns with feeding-fasting rhythms^9^, and that the abundance of certain protein cargos exhibits 24-hour rhythms in sEVs released from synchronized tendon fibroblasts in vitro^10^. In addition, the human plasma proteome displays rhythmic abundance of a wide-range of proteins and hepatokines and disrupting the timing of food intake misaligns these rhythms^11–13^. Whether these secretory processes and their protein cargo are dynamically regulated by circadian clock control in the liver, and whether this regulation differs by sex, remains unclear.

The temporal dynamics of hepatic protein secretion may be governed by multiple regulatory layers. We have shown that clock transcription factors target secreted protein genes^14^ and that CRY regulates the transcription of *Col18a1*, the parent gene of the secreted peptide endostatin^15^. Yet, longstanding evidence demonstrates discordance between rhythmic mRNA expression and protein abundance in the liver, including among secreted proteins^16^. The rate of translation of albumin is closely coupled to the rate of its secretion^17^, implicating translation as a key regulatory step. However, hepatic protein production does not reliably predict circulating abundance for many proteins, suggesting that additional mechanisms, including secretion dynamics and turnover in circulation, contribute to hepatokine levels in the blood. There is a need to determine how these distinct regulatory layers contribute to the temporal control of hepatic protein secretion and circulating hepatokine abundance.

Prior studies including our own have utilized primarily ex vivo or in vitro approaches to study temporal mechanisms of hepatic protein secretion, which do not capture circulation-level regulation, or have extrapolated regulatory insights from independent readouts at specific steps in the secretion process and not necessarily the whole dynamic secretion process itself^9,15^. Recent technical advances have begun to mitigate these limitations by enabling secreted proteins to be tracked in live animals from their cell of origin into the blood. These approaches have led to the identification of cell-type-specific endocrine signatures and have provided insights into how hepatic protein secretion is regulated by disease states and exercise^18–22^. Despite these advances, the temporal organization of the hepatic secretome in the blood remains elusive. As the liver continuously adapts to daily changes in metabolic demands, defining how the signature of circulating hepatokines and liver-derived sEV cargo changes across day and night, and the extent to which these changes are governed by the hepatic circadian clock and sex, is essential to understanding the dynamic regulation of liver endocrine function.

Here, we leveraged proteomic approaches to profile circulating hepatokines in live mice and liver-derived sEV cargo ex vivo across day and night and determine their regulation by the hepatic clock and sex. Distinct temporal signatures of classically and unconventionally secreted proteins are identified, revealing clock-dependent regulation of hepatokines and sEV cargo associated with diverse metabolic functions. Integrative analyses across transcription, protein abundance, and secretion uncover multiple layers of temporal regulation, while translational analyses incorporating human circadian plasma proteomic data highlight clinical relevance of temporally regulated hepatokines as disease biomarkers and emerging therapeutic targets.

## Results

### Measuring Circulating Hepatokines at Opposing Circadian Phases

To quantify circulating hepatokines during light and dark circadian phases in live animals, we utilized in situ Secretory protein Labeling via ER-anchored TurboID (iSLET) methodology^21^, wherein SEC61β anchors the biotin ligase TurboID to the ER membrane, allowing TurboID to selectively biotinylate classically secreted proteins as they transit through the ER (Fig. 1A). We generated a pAAV8-TBG-Sec61β-V5-TurboID construct that specifically infects hepatocytes (Fig. S1A) and, upon exogenous biotin treatment, efficiently labels their secreted proteins before release into the circulation (Fig. S1B-C). Male and female wild-type (WT) and hepatocyte-specific *Bmal1* knockout mice (Bmal1^hep-/-^) mice were entrained to a 12-h light, 12-h dark cycle and injected with 10^12^ genomic copies of virus. Four days later, mice were administered biotin in the drinking water (2.5 mg/mL) to label secreted proteins, and then harvested for plasma four days after injection during daytime at ZT8 or nighttime at ZT20, corresponding to peak activation or repression phases of the molecular clock, respectively (Fig. 1B).

**Figure 1:**
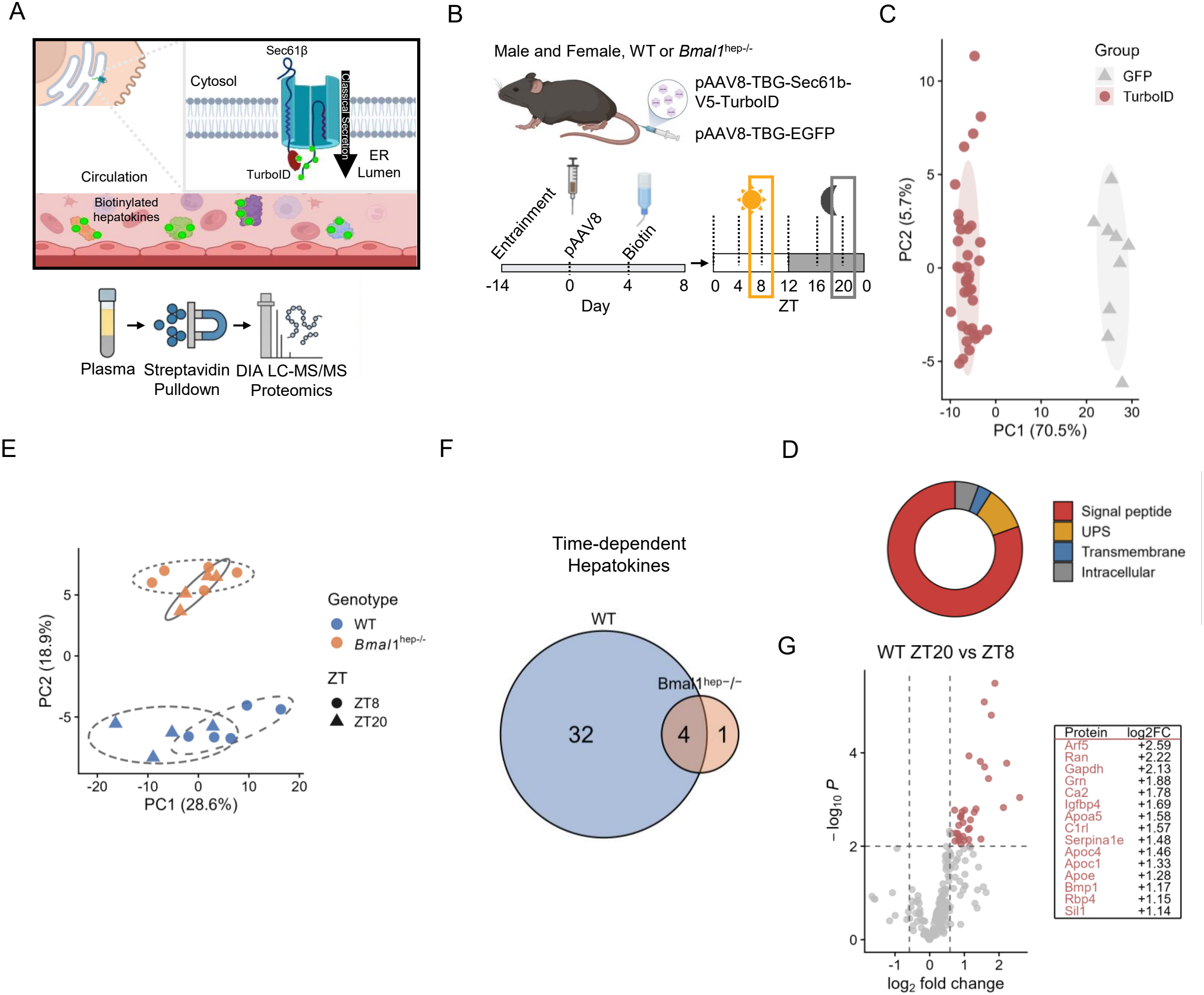
Day and Night Signatures of the Liver-derived Plasma Proteome. (A) Schematic representation of TurboID biotinylation of classically secreted proteins in hepatocytes, collection of biotinylated proteins in the plasma and immunoprecipitation/mass-spectrometry workflow. (B) Experimental design for viral transduction in vivo (n= 4-6 per group). (C) Principal Component Analysis (PCA) comparing all 250 proteins in background (GFP, *n* = 9) compared to biotinylated proteins (TurboID, *n* = 38). (D) Outcyte prediction result distribution of the enriched proteins (FDR < 0.05, Log2FC > 1). (E) Principal Component Analysis (PCA) of the 213 enriched liver-derived plasma proteome in male mice (*n* = 4). (F) Venn Diagram of the number of time-dependent proteins in WT and *Bmal1^hep-/-^* circulating hepatokines based on a moderated t-test via empirical bayes generated by limma and a p-value threshold (P < 0.01, log2FC cutoff > 0.585). (G) Volcano plot of time-dependent proteins and table of the top 15 proteins by log2FC.

Analysis of locomotor activity confirmed that biotin treatment did not overtly affect behavioral rhythmicity (Fig. S1D). Despite nocturnal drinking behavior, plasma biotin concentration was consistent between day and night samples and elevated in all groups more than 80-fold over endogenous biotin concentration (Fig. S1E). Western blot of viral markers showed that hepatic Sec61β-V5-TurboID expression was similar between all groups (Fig. S1G) ^19,23,24^. These data indicate comparable labeling capacity across all animals in the study.

To quantify biotin-labeled hepatokines, we performed streptavidin enrichment of plasma followed by DIA LC-MS/MS proteomic analysis, which revealed 213 proteins significantly enriched (FDR < 0.05, Log2FC > 1) above background control levels in plasma from biotin-treated pAAV8-TBG-EGFP mice. All experimental groups were similarly enriched, as shown by principle component analysis (PCA) (Fig. 1C) and heatmaps (Fig. S1H-I), indicating comparable overall labeling across sex, genotype, and timepoint. Approximately 80% of enriched proteins contained signal peptides (Fig. 1D) and enriched proteins corresponded to hepatokine-related gene ontology terms consistent with labeling and identification of classically secreted plasma proteins (Fig. S1J). The enriched labeled proteins contained diverse hepatokines spanning core homeostatic functions (e.g., albumin, transferrin, and other transport proteins) and metabolism and inter-organ signaling (e.g., FETUB, AHSG, PLTP, APOA1, SERPINF1, and RBP4), spread across many orders of magnitude of abundance (Fig. S1J). Together, these data demonstrate efficient labeling and quantification of a broad repertoire of hepatokines across sex, *Bmal1^hep^* genotype, and circadian phase in vivo.

### Nighttime Enrichment of Circulating Hepatokines is BMAL1-dependent

Next, we assessed the overall effects of time-of-day, sex, and *Bmal1* status on circulating hepatokines. PCA revealed separation of samples driven by all three variables, with a notable separation by sex (Fig. S2A-C). For this reason, we present analysis of males and females separately, with male data shown in the main figures and Fig. 5 describing sex differences. PCA of males revealed clear separation by genotype along PC2 (18.9% of variance) and less pronounced, but appreciable, separation by timepoint in WT samples along PC1 (28.6% of variance) (Fig. 1E). Given the targeted nature of this ∼200 protein dataset, differential protein abundance was defined by an empirical bayes-moderated t-test implemented using limma, with a nominal *P* < 0.01 and 50% change cutoff, with FDR-adjusted *P*-values reported in the data tables (Table S1). This analysis revealed 36 time-dependent proteins in WT mice (Fig. 1F, 2A-B). Notably, all of these hepatocyte-secreted proteins were more abundant in the plasma at ZT20 (Fig. 1G), and nearly all lost time-dependence in *Bmal1*^hep-/-^ mice, suggesting that classical secretion is heightened by the hepatic clock during the dark, active phase.

The dark, active phase was characterized by elevation of hepatokines involved in several functions, with lipid homeostasis and proteolytic pathways emerging as primary clusters from enrichment analyses (Fig. 2C). We observed *Bmal1*-dependent elevation of apolipoproteins involved in triglyceride-rich lipoprotein metabolism (APOA5, APOC3, APOC1, APOC4), hepatic uptake of chylomicron and VLDL remnants (APOE), and HDL-associated lipid signaling and function (APOM), indicating circadian regulation of protein secretion that may help remodel, distribute, and clear circulating lipids during the feeding phase (Fig. 2D). Loss of this temporal regulation may contribute to the dysregulation of VLDL production, plasma triglycerides, and cholesterol observed following liver clock disruption, as well as to the worsened metabolic phenotypes of these mice on high-fat diets or the *Apoe*^−/−^ background^25^. Notably, APOA5 and APOC3 were simultaneously elevated despite exerting opposing effects on triglyceride-rich lipoprotein clearance, with APOA5 promoting and APOC3 inhibiting this process^26^.

**Figure 2:**
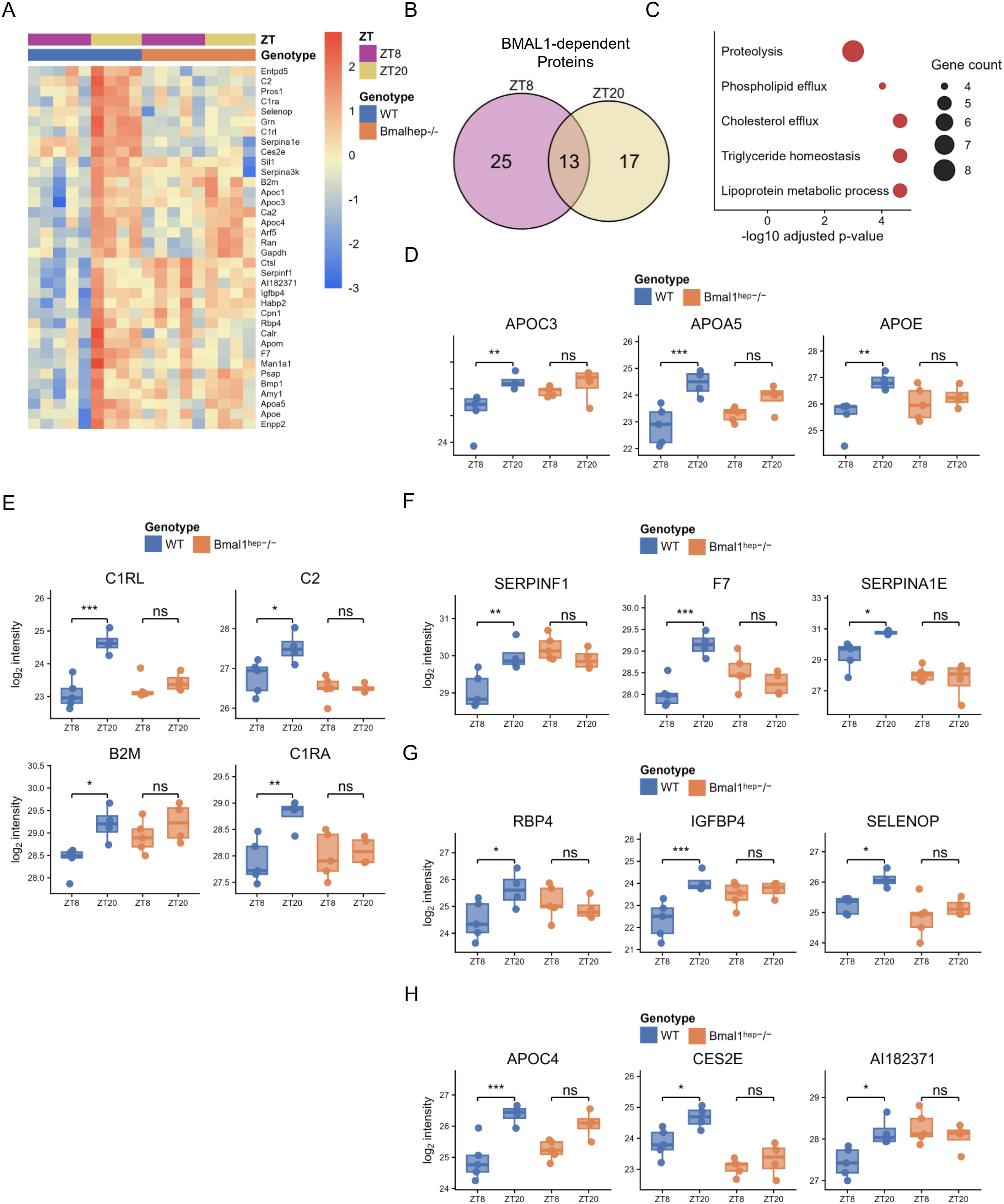
**An Active Phase Circulating Hepatokine Signature Regulated by Hepatic *Bmal1*** (A) Heatmap of all time-dependent circulating hepatokines across all groups (n = 4-6 mice per group). (B) Venn diagram of *Bmal1*-dependent proteins at either ZT8 or ZT20 (P < 0.01, log2FC > 0.585). (C) DAVID GO enrichment of time-dependent proteins increased at ZT20. (D) Representative apolipoprotein plots. (E) Representative plots for complement and immune function. (F) Representative plots for extracellular/vascular proteases. (G) Metabolically relevant representative proteins. (H) Representative plots for understudied or uncharacterized temporal circulating hepatokines. Statistical significance was determined by limma across time-points within each genotype.*P < 0.05, **P < 0.01, ***P < 0.001. APOC3 – apolipoprotein C-III; APOA5 – apolipoprotein A-V; APOE – apolipoprotein E; C1RL - complement C1r subcomponent-like protein; C2 – complement c2; B2M – beta-2-microglobulin; C1RA - complement C1r-A subcomponent; SERPINF1 – serine (or cysteine) peptidase inhibitor, clade F, member 1; F7 – coagulation factor VII; SERPINA1E - serine (or cysteine) peptidase inhibitor, clade A, member 1E; RBP4 – retinol binding protein 4; IGFBP4 – insulin-like growth factor binding protein 4; SELENOP – selenoprotein p; APOC4 – apolipoprotein C-IV; CES2E – carboxylesterase 2E; AI182371 - expressed sequence AI182371.

The dark phase was also marked by increased complement and innate immune proteins, including C1RA, C1RL, C2, and B2M. C1RA, C1RL, and C2 are components of the complement system that promote activation and amplification of innate immune defense^27^, whereas B2M is a component of MHC class I that supports antigen presentation to CD8+ T cells^28^(Fig. 2E). These findings suggest circadian regulation of liver-derived systemic immune surveillance proteins to align specific features of innate immune capacity with the increased microbial and xenobiotic exposure that accompanies feeding. Consistent with this notion, time-of-day strongly influences the lethality of LPS^29^ and hepatocyte-specific *Bmal1* deletion has been shown to alter systemic inflammatory responses and increase susceptibility to viral infection^30^ and endotoxemia stress^31^, supporting a broader role for the liver clock in coordinating host defense with secreted proteins.

Additional nighttime-enhanced secreted proteins were involved in coagulation and vascular proteolysis (F2, F7, PROS1, HABP2, CPN1, SERPINA1E, SERPINA3K, SERPINF1), macronutrient metabolism (IGFBP4, SELENOP, CES2E, RBP4), and extracellular matrix remodeling (CTSL, BMP1) (Fig. 2E-G). Coagulation, fibrinolysis, and vascular proteolytic activity exhibit circadian rhythm in humans and animal models^32–34^. CTSL functions intra- and extra-cellularly with broad proteolytic activity, including cleavage of the COL18A1 c-terminus to release endostatin, a circulating peptide that we previously identified as a temporal signal of liver-to-adipose crosstalk^35^. Among the metabolic regulators identified, SELENOP is a well-characterized hepatokine whose excess impairs insulin signaling^36^, suggesting that temporal regulation of its secretion could help explain the recently reported diurnal pathophysiology of insulin resistance in metabolic-dysfunction associated steatotic liver disease (MASLD)^37^. Furthermore, insulin-like growth factor-binding proteins (IGFBPs) regulate central pathways underlying metabolic disease, yet a mechanistic role of secreted IGFBP4 remains comparatively poorly understood compared to other IGFBPs^38^.

In addition to established factors, we identified several poorly characterized secreted proteins whose endocrine and circadian functions remain largely undefined, highlighting potentially novel clock-controlled endocrine signaling proteins (Fig. 2H). APOC4 is a circulating apolipoprotein associated with triglyceride-rich lipoproteins, its physiological role remains poorly understood^39^, raising the possibility that its rhythmic secretion contributes to temporal lipoprotein remodeling. SERPINA1E is a liver-derived serine protease inhibitor with limited functional characterization, and its nighttime enrichment may contribute to circadian control of extracellular proteolysis^40^. CES2E is notable because secretion of other CES2 family members is stimulated by exercise through rising lactate and can exert beneficial systemic metabolic effects^19^. However, the specific endocrine function of CES2E remains largely unknown. We also identified SIL1, ENTPD5, and MAN1A1 as temporal hepatokines (Fig. 2A), proteins whose canonical functions are primarily intracellular, raising the possibility of previously unrecognized time-of-day-dependent extracellular functions.

Comparing genotypes at day and night timepoints identified *Bmal1*-dependent regulation of circulating hepatokines of constitutively secreted soluble plasma proteins and membrane-associated proteins at both timepoints or a specific timepoint without temporal regulation of these hepatokines in WT mice. Notable proteins regulated in this manner were albumin and PLTP, two plasma carrier proteins, which were downregulated at both timepoints in *Bmal1*^hep-/-^ mice, and DSG2, a membrane-bound protein involved in angiogenesis, was elevated at both timepoints (Fig. S2D-F). Considering all proteins, enrichment analyses showed that hepatokines elevated by loss of hepatic *Bmal1* at nighttime were enriched for extracellular matrix organization, angiogenesis, and cellular oxidant detoxification, whereas those elevated during daytime were associated with retinol metabolic process and complement activation, raising the possibility that the clock may work to buffer temporal fluctuations for distinct groups of hepatokines (Fig. S2D-E).

### Quantification of Liver-derived Small Extracellular Vesicle (sEV) Protein Cargo During the Light and Dark Circadian Phase

In addition to classical secretion, hepatocytes release proteins through unconventional mechanisms, including as cargo within small extracellular vesicles (sEVs). Hepatically-derived sEVs and their protein cargo have been implicated in hepatic regeneration^41^, glucose homeostasis^42^, chronic hepatitis^43^, and metabolic dysfunction-associated steatotic liver disease (MASLD)^44^. Underlying circadian physiology in these diseases raises the question of whether the clock regulates protein cargo of liver-derived sEVs. To interrogate temporal aspects of protein secretion via sEV cargo, fresh liver tissue was harvested from male and female WT and *Bmal1*^hep-/-^ mice at ZT8 or ZT20, and incubated ex vivo according to our previously published method, after which intact sEVs were precipitated from the incubation media for protein extraction and DIA LC-MS/MS proteomic analysis (Fig 3A).

**Figure 3:**
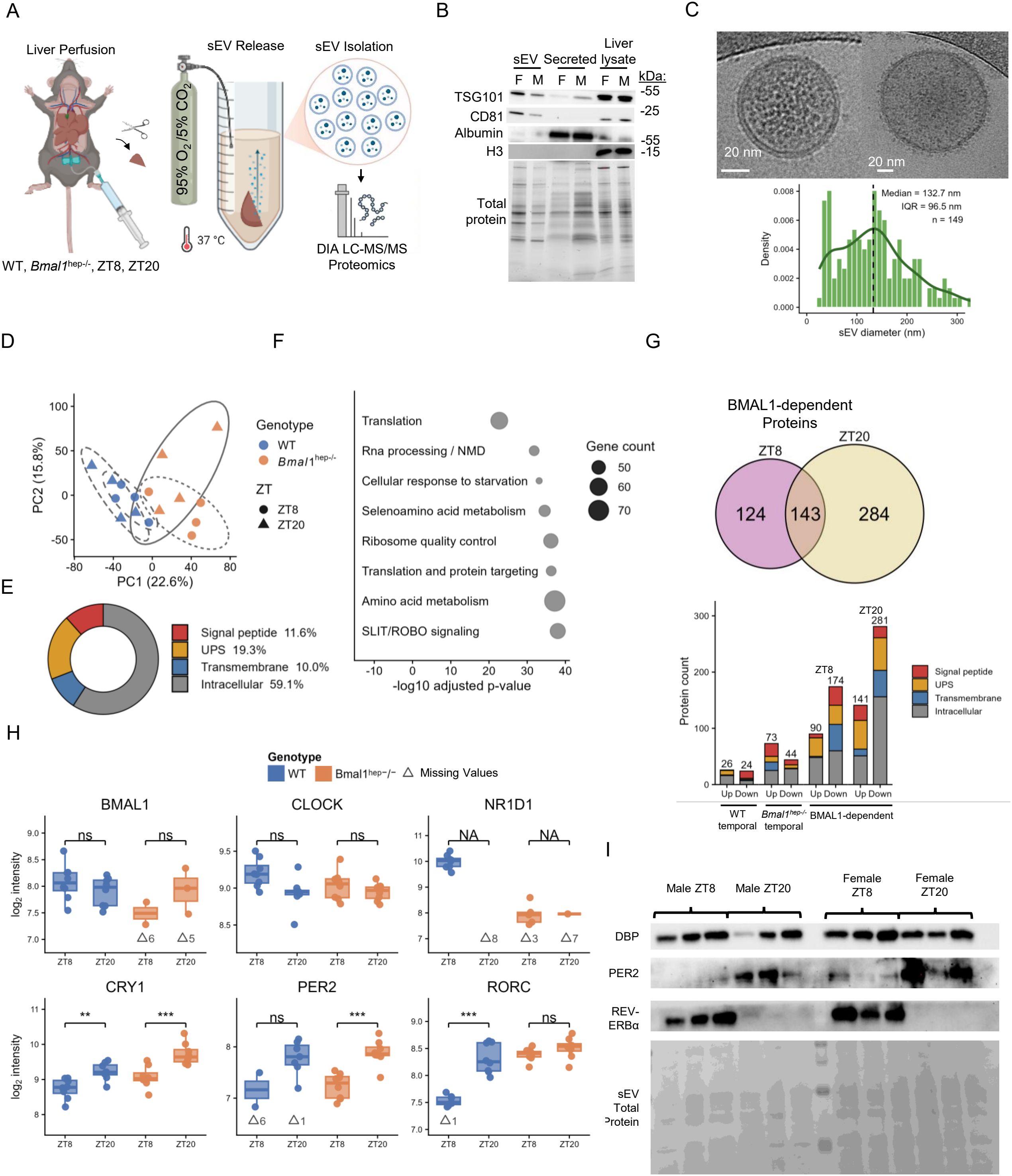
Temporal Quantification of Hepatic Protein Secretion as Small Extracellular Vesicle (sEV) Cargo. (A) Schematic for ex vivo liver-derived sEV collection and isolation followed by LC/MS proteomics. (B) Representative western blot probing for TSG101, CD81, Albumin, and H3 in the liver lysate, secreted fraction, and fraction enriched of isolated sEVs. n=4 independent replicates. (C) Representative image of sEVs (top) by CryoEM imaged at 130,000X (left) and 63,000X (right). Density plot (below) quantification of sEV diameter from CryoEM images (n = 3 independent biological replicates from WT mice). (D) PCA of sEV proteomes in male mice. (E) Outcyte prediction of proteins detected in sEVs. (F) Reactome ORA enrichment analysis for the top 250 proteins in sEVs by mean abundance. (G) Venn diagram (top) of BMAL1-dependent proteins at ZT8 or ZT20 (P < 0.01, log2FC > 0.585). Stacked bar (bottom) representing number of temporal and BMAL1-dependent proteins at ZT8 or ZT20 including direction of the effect. (H) Representative box plots of canonical clock proteins detected in sEVs of male and female mice (n = 4 mice per group). Open triangles denote the number of missing values in each group. Statistical significance determined from temporal contrast (ZT20/ZT8) within each genotype from limma. P values reported exclude missing values: **P < 0.01, ***P < 0.001, NA indicates where contrasts could not be estimated due to missingness. BMAL1 - brain and muscle ARNT-like 1; CLOCK - circadian locomoter output cycles kaput; NR1D1 - Rev-Erbα; CRY1 – cryptochrome circadian regulator 1; PER2 - period circadian protein homolog 2; RORC - nuclear receptor ROR-gamma (I) Representative western blot from an independent ex-vivo sEV isolation study showing DBP, PER2 and REV-ERBα at ZT8 and ZT20 in WT sEVs (n = 3 mice per group).

sEVs exhibited distinct protein banding patterns as compared to soluble secreted and liver lysate fractions and sEV fractions expressed the sEV markers CD81 and TSG101 (Fig. 3B, S3A-B). Cryogenic electron microscopy (cryo-EM) revealed the expected vesicle morphology, characterized by spherical shape, single enveloping membrane, protein densities, and a median diameter of 132.7 (IQR = 96.5 nm) (Fig. 3C, S3C). These data are consistent with a heterogeneous population of protein-cargo-carrying sEVs including exosomes and microvesicles^45^.

We performed DIA LC-MS/MS proteomics and quantified sEV proteins at considerable depth, identifying 7,043 proteins across a large dynamic range (Table S2). Consistent with sEV proteomes, we identified 92 of the top 100 exocarta sEV proteins (Fig. S3E), including 14 sEV outer membrane proteins, and sEV proteomes were comprised mostly of proteins with intracellular and unconventionally secreted designations (78.4%) (Fig. 3D). The top 250 most abundant sEV proteins were enriched for metabolic and proteostasis pathways, with the sEV proteome generally reflecting the liver proteome (Fig. 3F, Table S3).

### BMAL1 Regulates a Subset of Liver-derived sEV Protein Cargos

PCA revealed separation of samples by genotype across PC1 (22.6%) without marked separation by time-of-day (Fig. 3D, S4A-D). A larger effect of genotype versus timepoint was also reflected in limma comparisons, which identified 350 (∼5% of total proteome) *Bmal1*-dependent proteins as compared to just 53 time-dependent proteins in WT sEVs (FDR <0.1, ± 50% change, Fig. 3G). The effect of hepatocyte *Bmal1* deletion on sEV proteins was more pronounced during the dark phase (264 differentially expressed proteins at ZT8 versus 422 at ZT20), and these proteins tended to be downregulated in *Bmal1*^hep-/-^ sEVs (Fig. 3G), consistent with loss of a transcriptional activator. Top sEV proteins by fold change (>2-fold) in WT included several collagen proteins (COL4A2, COL1A1, COL1A2, COL18A1) increased during daytime and lipid metabolism proteins (HMGCR, MID1IP1, ACOT2/4, HINT2) increased during nighttime (Fig. S3F-H).

Unexpectedly, canonical clock proteins were detected among WT time-dependent sEV proteins (CLOCK, CRY1, PER2, and RORC). Although BMAL1, CLOCK, DBP, NR1D1, RORC, PER2, CRY1, and CRY2 were among the lower abundant sEV proteins, their temporal abundance largely recapitulated the well-established circadian profiles of these proteins in the liver (Fig. 3H). In certain cases, sEVs from *Bmal1*^hep-/-^ mice lost temporal patterning of clock protein cargo, with RORC and NR1D1 losing time-of-day-dependent abundance in *Bmal1*^hep-/-^ sEVs (Fig. 3H). In contrast, CRY1 and Per2 temporal patterns were maintained in *Bmal1*^hep-/-^ sEVs. NR1D1 was not detected at ZT20 in WT sEVs and was not detectable in more than half (10 of 16) of the sEVs from mice lacking hepatic *Bmal1*, which aligns with a loss of its transcriptional activation by BMAL1:CLOCK. Notably, some BMAL1 peptides were detected in 5 of 16 *Bmal1*^hep-/-^ sEV samples yet genotype was confirmed further confirmed by Western blot (Fig. S3D). Clock protein expression was similar in male and female sEVs. We validated the expression of PER2, DBP and REV-ERBα by Western blot in liver-derived sEVs (Fig. 3I) and CRY1 and BMAL1 in AML12 hepatocyte-derived sEVs (Fig. S3I). These results raise the possibility that sEV cargo may convey information related to the circadian state of the liver to target tissues or that the presence of clock proteins in sEVs may serve other, yet-to-be-identified biological functions.

Several functional clusters emerged from enrichment analyses of *Bmal1*-dependent sEV proteins (Fig. 4A-H). Enzymes spanning the mevalonate pathway and sterol biosynthesis, including HMGCS1, MVK, IDI1, FDPS, and LSS, were more abundant in *Bmal1*^hep-/-^ sEVs at ZT8 and ZT20, revealing increased sEV export of cholesterol biosynthetic machinery in sEVs following ablation of the hepatic clock (Fig. 4F, S4E). Cytochrome P450 enzymes that oxidize xenobiotics (CYP2C55, CYP2B10, and CYP2A5) were also upregulated at both timepoints, whereas five glutathione S-transferases (GSTM2, GSTM3, GSTM6, GSTM7, GSTP3) which detoxify reactive compounds by conjugating them to glutathione and six subunits of the MCM replicative helicase complex (MCM2-7) were upregulated specifically during daytime at ZT8, revealing daytime-specific enrichment of glutathione- and DNA replication-associated cargo (Fig. 4C, S4E).

**Figure 4:**
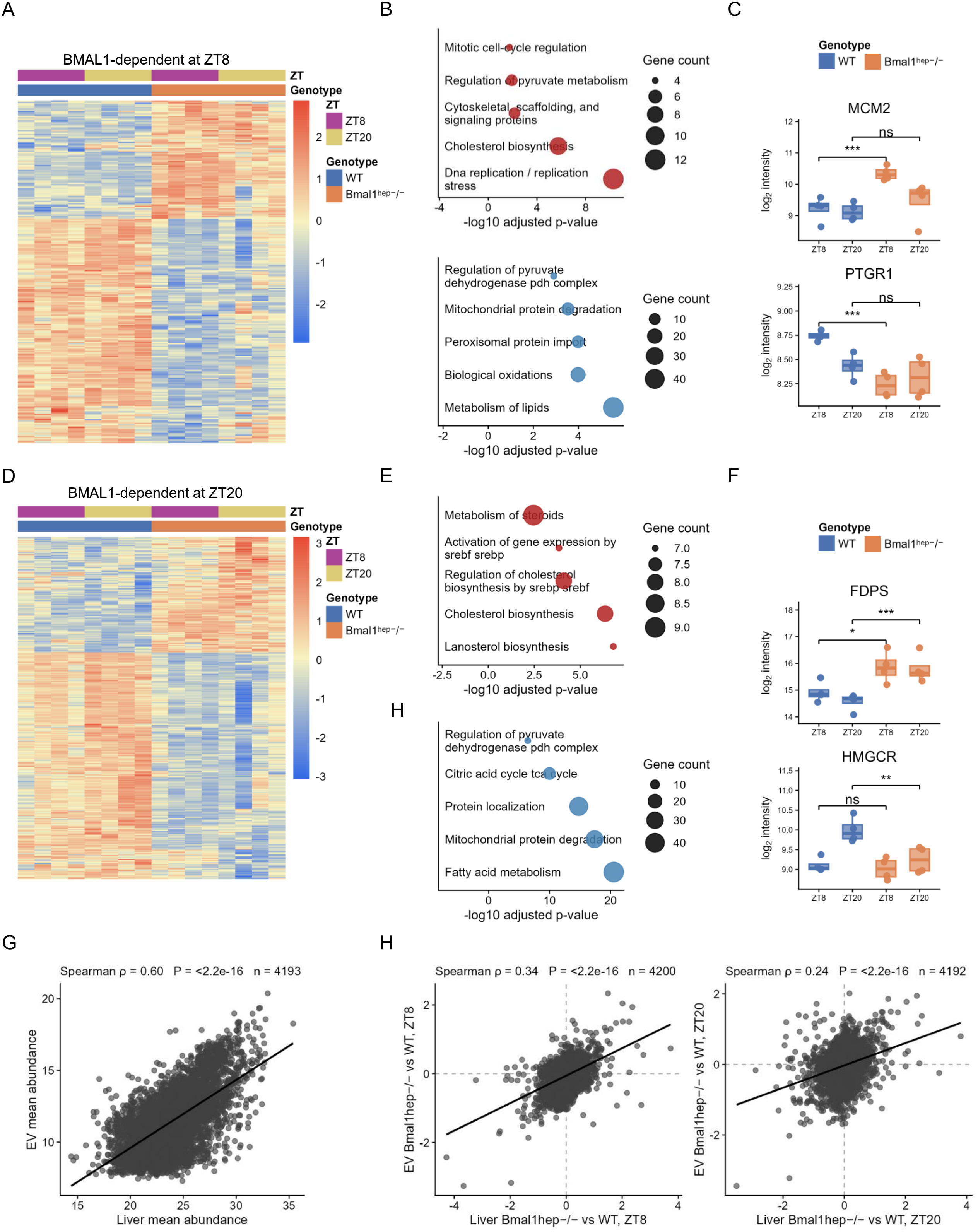
Hepatic *Bmal1* Remodels a Subset of Liver-Derived sEV Protein Cargo. (A) Heatmap of BMAL1-dependent proteins in sEVs at ZT8. (B) Reactome ORA enrichment of pathways that are either increased (top) or decreased (bottom) at ZT8 in *Bmal1^hep-/-^* sEV protein cargo. (C) Representative box plots of proteins exhibiting patterns reflective of pathway analysis. Statistical significance determined shown as temporal contrast within each genotype by limma. ***P < 0.01. MCM2 - minichromosome maintenance complex component 2; PTGR1 – prostaglandin reductase 1. (D) Heatmap of BMAL1-dependent proteins at ZT20. (E) Reactome ORA enrichment of pathways increased (top) or decreased (bottom) at ZT20 in *Bmal1^hep-/-^* sEV protein cargo. (F) Example proteins following patterns exhibited in pathway analysis. FDPS - farnesyl pyrophosphate synthase; HMGCR - 3-hydroxy-3-methylglutaryl-coenzyme A reductase. (G) Scatter plot of mean protein abundance in the liver versus ‘s for proteins detected in both datasets. Spearman’s rank correlation coefficient (ρ) and corresponding nominal P value are shown. Each point represents one protein. (H) Scatter plots comparing genotype-dependent log2 fold changes (*Bmal1^hep−/−^* versus WT) in liver and sEV proteins at ZT8 (left) and ZT20 (right). Each point represents a protein quantified in both datasets with sufficient coverage for differential abundance analysis using limma. Spearman’s rank correlation coefficient (ρ) and corresponding nominal *P* values are shown.

**Figure 5:**
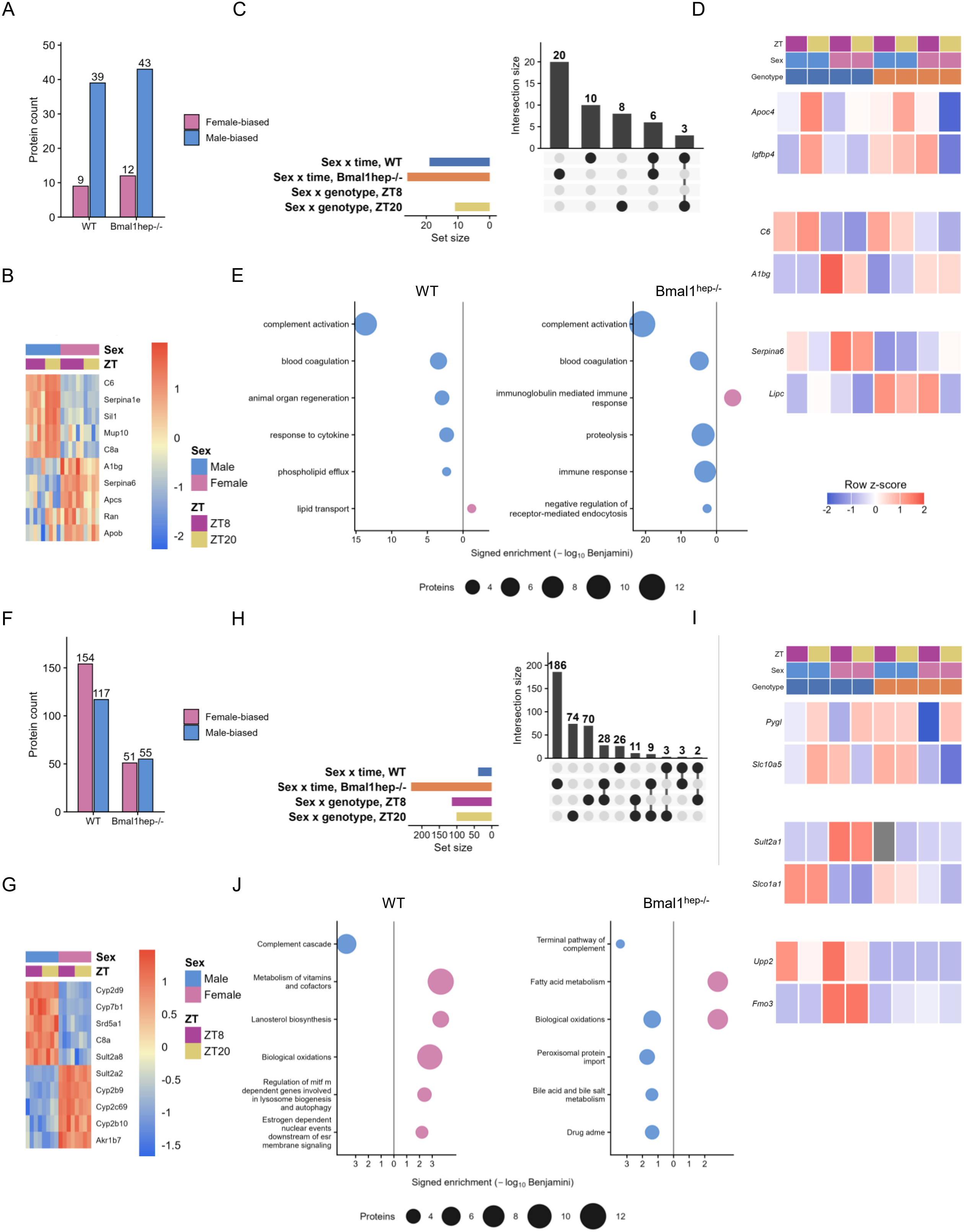
Sexual Dimorphism in Hepatic Secretory Output and its Temporal Regulation. (A, F) Volcano plots of male-biased proteins shown in blue and female-biased in pink defined by a P < 0.01 and log2FC cutoff 0.585 across samples pooled by time in circulating hepatokines (A) and sEVs (F). (B, G) Heatmaps of the top 5 sex-dependent proteins that are male- (top) or female-biased (bottom) in TurboID (B) or sEVs (G). (C, H) Upset plots of the interaction model accounting for sex-by-time interactions for each genotype, and sex-by-genotype at each timepoint in TurboID (C) and sEVs (H). Statistical analysis defined by sex-by-genotype or sex-by-time effects by limma (P < 0.01, log2FC cutoff > 0.585) (E, J) ORA Enrichment analysis for sex-bias (blue = increased in males, pink = increased in females) in both genotypes in TurboID (E) and sEVs (J). (D, I) Heatmaps representing Z-score of representative proteins exhibiting sex-by-gentoype and sex-by-time intreactions in TurboID (D) and sEVs (I).

Downregulation of lipid metabolism proteins was a feature of both ZT8 and ZT20 *Bmal1*^hep-/-^ sEVs (e.g., CPT1A, ACOT2-4, ACAAs), yet distinct signatures were observed for the two circadian phases. At ZT20, loss of *Bmal1* produced a larger and broader suppression of proteins involved in mitochondrial and peroxisomal fatty acid oxidation, including canonical machinery for fatty acid import (CPT2, ABCD1, ABCD3), b-oxidation (ACOX1, HSD17B4, HADHA, HADHB, HADH, ACADM, ACADL, ACADS, ECI1), and acyl-CoA reactions (ACSL1, ACSM1, ACSM3, ACOT11, CRAT). By contrast, ZT8 was marked by fewer oxidation proteins and a distinct downregulation of triglyceride and lipid synthesis enzymes, including DGAT2 and SCD1 (Fig. S4G). These features of sEV cargo proteins match previous circadian liver proteomes showing substantial nighttime enhancement of proteins involved in lipid metabolism as a whole^14,46^, including synthesis, remodeling, transport, and oxidation, yet these processes may be further separated temporally in sEV cargo according to catabolic vs anabolic activities. In effect, this *Bmal1*-dependent tuning of sEV cargo may serve to remove metabolic machinery from the liver and thereby lower local metabolic capacity or to deliver metabolic machinery to distal target tissues, where it could modify or enhance metabolic activity according to time-of-day requirements. Additional downregulated proteins in *Bmal1*^hep-/-^ sEVs included sets of xenobiotic and nitric oxide biosynthetic proteins specifically at ZT8 and mitochondrial and amino acid metabolism proteins specifically at ZT20.

To determine whether regulation of sEV proteomes by time-of-day and *Bmal1* largely reflects upstream regulation of the hepatic proteome, we correlated protein abundances and fold changes between genotypes. Irrespective of genotype or timepoint, liver and sEV proteomes exhibited a moderate positive correlation (ρ = 0.60) (Fig. 4G), with a similar relationship observed in WT (ρ = 0.61) and *Bmal1^hep-/-^* (ρ = 0.58) (Fig. S4C). In contrast, *Bmal1*-dependent changes were only weakly concordant between liver and sEV compartments at ZT8 and ZT20 (ρ = 0.34 at ZT8 and ρ = 0.24 at ZT20) (Fig 4H, S4D). Thus, despite a general correspondence between hepatic and sEV protein abundance, *Bmal1*-dependent changes in the sEV proteome are not simply reflections of changes in hepatic protein abundance, suggesting that the hepatic clock may also regulate processes governing sEV cargo selection, loading, or release.

### Sex Influences Hepatic Protein Secretion and Its Regulation by Time and *Bmal1*

Sexual dimorphism in hepatic and plasma proteomes is well-characterized^47,48^, but how sex influences protein secretion from the liver is unclear. PCA of hepatokine and sEV datasets indicated a considerable effect of sex on hepatic protein secretion (Fig. S2B, S4B). To determine hepatokines exhibiting sex differences, we performed a direct comparison of males and females irrespective of timepoint and identified 48 sexually dimorphic proteins in WT, of which more than 80% were male-biased (i.e., lower in females) (Fig. 5A-E, S5A-D). Male-biased proteins were dominated by humoral innate immune and hemostatic proteins including coagulation factors and regulators (F7, F9, F13B, PROC), complement initiation and regulatory proteins (C1RL, C2, C4B, C4BPA, CFHR4) and terminal pathway components (C6, C8A, C8B, C8G, C9), as well as APOA family proteins that associate with HDL (APOA1, APOA2) and regulate triglycerides (APOA5) (Fig. 5E). Additional male-biased proteins included carboxylesterase 2-family paralogs (CES2A, CES2C, CES2E), endocrinized receptor peptides (EGFR, LIFR), and other biologically active hepatokines (B2M, CALR, PEDF). In contrast, female-biased proteins were fewer in number (Fig. S5A), included well-established plasma glycoproteins such as APOB, APCS, and SERPINA6 (Fig. 5B), and were enriched for proteins involved in lipid transport in WT mice (Fig. 5E).

To determine temporal aspects of sexually dimorphic hepatokines, we modeled sex together with genotype or timepoint. Time-by-sex analysis revealed 19 hepatokines with an interaction effect (39.58% of sex-dependent proteins), all of which were lower in females at ZT20 and either not temporally regulated or, in contrast to males, were elevated at ZT8 (Fig. 5C, S5B). Of these, 10 were male night-enhanced proteins (ARF5, RAN, GAPDH, CA2, APOA5, SERPINA1E, SERPINA3K, SIL1, APOM, C2) and the other nine included regulatory proteins of complement and innate immune defense (C9, CFI, CFH, MASP2) as well as endocrinized receptor peptides (EGFR, LIFR). Notably, although complement and innate defense pathways were targeted in both males and females, the specific proteins contributing to these pathways and their temporal regulation differed, suggesting sex-specific organization of systemic immune function.

Genotype-by-sex analysis identified 11 hepatokines with different responses specifically at ZT20, including proteins that were unaffected by hepatocyte *Bmal1* deletion in females (SERPINA1E, CD5L, IGFALS, SERPINA1A) and proteins that were altered in both sexes but in opposite directions (EGFR, PROC, SERPINA3K) in males and females (Fig. S5D). The sex-specific responses of PROC and EGFR are consistent with known interactions between the circadian clock and the growth hormone (GH) axis. PROC is a GH-regulated anticoagulant whose hepatic expression contributes to sex differences in thrombosis^49^, while hepatic EGFR exhibits both appreciable sexual dimorphism and circadian variation^50,51^. Thus, the opposite effects of *Bmal1* deletion on PROC and EGFR in females may reflect sex-specific clock control of specific aspects of hemostatic and growth-factor signaling.

Next, we performed a direct comparison of male and female sEV proteomes, first defining key sex differences irrespective of time point, and identified 271 sexually-dimorphic sEV cargo proteins (Fig. 5F-J, S5E-H). Female sEVs contained a stronger protein signature for xenobiotic metabolism, including enzymes mediating phase I oxidation steps (CYP2B9, CYP2B10, CYP2B13, CYP2C40, CYP2C68, CYP2C69, CYP2A5, CYP3A44, FMO1, FMO2) and subsequent phase II conjugation steps mediated by sulfotransferases (SULT1A1, SULT1C2, SULT1D1, SULT2A2), glutathione-s-transferases (GSTT2, GSTT3, GSTM7, GSTO1, MGST3), and UDP-glucuronosyltransferases (UGT1A5). Cytochrome P450 and sulfotransferase enzymes were among the proteins with the highest female/male log fold changes (e.g, SULT2A2, 4.2 logFC). Female sEVs were also enriched for proteins involved in fatty-acid, peroxisomal, and sterol/lipid metabolism, as well as interferon-responsive innate immune proteins. Conversely, female sEVs exhibited reduced representation of proteins involved in complement activation, coagulation and fibrinolysis, humoral host defense, and extracellular protease regulation. Female-low sEV cargo also included proteins involved in ER proteostasis, vesicle trafficking, and protein-quality control, together with proteins involved in fatty-acid, bile-acid, and steroid metabolism.

Analysis of sex-by-genotype interactions revealed that hepatocyte *Bmal1* further modified the sex bias of xenobiotic detoxification, lipid/sterol and bile-acid metabolism, and central intermediary/one-carbon metabolism proteins in sEVs (Fig. 5H). Among these, sulfation enzymes were among the most strongly affected proteins (Fig. 5I-J). Further comparisons including time-of-day as a variable revealed a small set of sEV proteins whose temporal regulation was opposite in females as compared to males (Notable examples: RBP1, MVK, GLDC, CYP2F2, PTGR1, ACSS3, SNX2) and the sex differences influenced by hepatocyte *Bmal1* deletion from pooled analysis tended to be temporally organized (just ∼15% ZT8—ZT20 overlap). Most notably, the previously observed female bias in xenobiotic metabolism enzymes was more prominent at ZT8, while the female-low bias in hemostasis tended to be more prominent at ZT20. Given the previously described role of the clock in driving sexually dimorphic metabolism in the liver, these data show a role of *Bmal1* in regulating hepatic sexual dimorphism of specific functions through secreted proteins and sEV cargo.

### Integrative Analysis Reveals Multiple Patterns of Temporal Information Across Regulatory Layers of Secretion

Temporal variation in circulating hepatokines may arise at one or more regulatory layers, including transcription, hepatic protein abundance, secretion, and turnover in the circulation (Fig. 6A). To assess where temporal and *Bmal1*-dependent regulation arises across molecular layers, we calculated pairwise Spearman rank correlations (ρ) of abundance between hepatokine and sEV proteomes generated here and liver RNA-seq^52^ and liver proteome^15^ data under matched experimental conditions (Table S5). To account for delay between peak mRNA and peak protein abundance reported for rhythmic hepatic genes^16^, we utilized transcript abundances 2 hours prior to proteomic timepoints.

**Figure 6:**
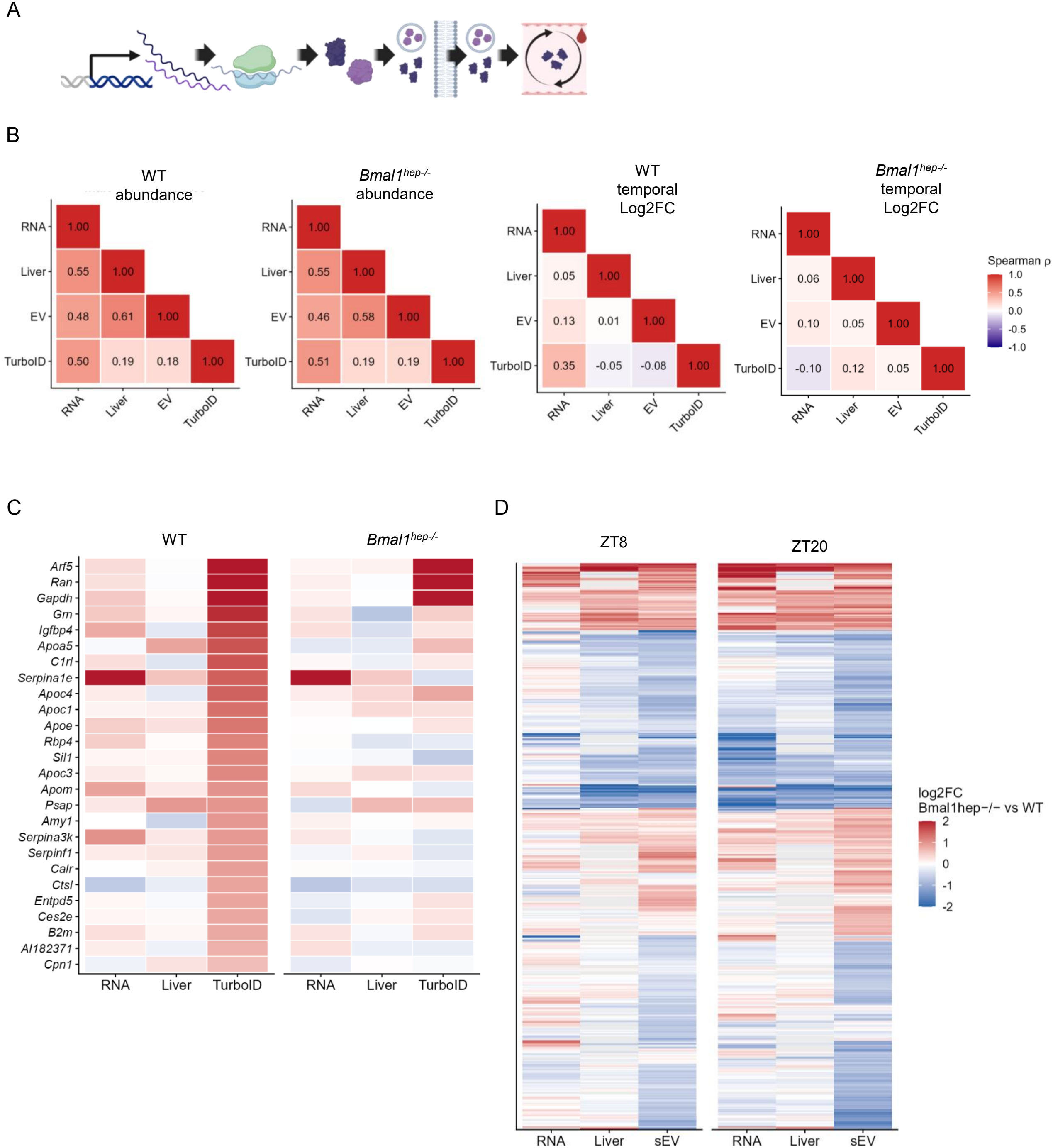
Time and Genotype Modify the Regulatory Layers of Hepatic Protein Secretion. (A) Graphical depiction of the molecular layers from transcription to translation and intracellular trafficking to extracellular abundance. (B) Correlation heatmaps across regulatory layers. Each cell represents a Spearman rank correlation coefficient using all genes/proteins quantified in each pair of molecular layers being compared. Heatmaps showing correlations of mean abundance of proteins/genes in WT (leftmost) and in *Bmal1^hep-/-^* (second from left) as well as correlations of temporal log2FC of all overlapping proteins/genes in WT and *Bmal1^hep-/-^* mice (right). (C) Heatmaps of the time-dependent circulating hepatokines across liver RNA, liver protein and TurboID shown in both WT (left) and *Bmal1^hep-/-^* (right), gray cells indicate that the protein/gene was not detected in that layer. (D) Heatmaps of all BMAL1-dependent proteins at ZT8 (left) or ZT20 (right) in sEVs across each biological layer.

Pooling ZT8 and ZT20 samples, WT abundance profiles showed moderate positive correlations between most regulatory layers, except for circulating hepatokine abundance, which correlated very weakly with liver protein or sEV protein (Fig. 6B). Similar relationships were observed in *Bmal1*^hep-/-^ datasets, indicating that hepatocyte *Bmal1* deletion did not globally alter the correspondence between layers. Separating samples by timepoint, we found that while log fold changes (night/day) were generally poorly correlated between the layers, liver RNA and circulating hepatokine log fold changes showed a weak positive correlation in WT that was lost (and trended negative) in *Bmal1*^hep-/-^ (Fig. 6C), suggesting that *Bmal1*-dependent transcriptional regulation contributes to temporal variation of hepatokines in the blood, even though protein abundance does not track well with circulating abundance.

Heatmaps of night-to-day log fold changes for time-dependent circulating hepatokines revealed multiple patterns of temporal regulation across regulatory layers. For some hepatokines, temporal changes propagated from liver RNA to liver protein and circulating abundance (e.g., SERPINA1E, SERPINA3K, SERPINF1, APOE, APOM, RBP4), whereas temporal changes in others were apparent only in the circulation, indicating regulation via secretion and/or turnover in the blood (Fig. 6C).

To quantify the extent to which regulation was propagated from one layer to the next, we developed a concordance score which integrated the direction and significance-weighted magnitude of log2FC across sequential transitions from RNA to liver and liver to circulating abundance (Fig. S6A-D). This framework distinguished proteins with distinct regulatory patterns apparent in heatmap visualizations, for example, APOE, APOM, and RBP4 had higher concordance scores, indicating propagation of temporal regulation from RNA to the circulation, whereas CTSL and ENTPD5 exhibited lower scores, indicating regulation emerging downstream of liver abundance. *Bmal1*-dependent regulation of albumin was highly concordant, with reduced abundance across RNA, liver protein, and circulatory levels, at ZT8 and especially ZT20 (Fig. S6D).

Next, because sEV proteins were influenced more by *Bmal1* status than timepoint, we investigated how *Bmal1*-dependent regulation of sEV cargo was propagated across RNA to liver and ultimately to sEV abundance. Heatmaps revealed that many genotype-effects were directionally conserved from RNA to sEV abundance, especially at ZT20, whereas fewer proteins diverged from liver to sEV abundance (Fig. 6D). Analysis of the propagation across layers showed that 61.3% of *Bmal1*-dependent sEV proteins at ZT8 and 70.2% at ZT20 exhibited directional concordance across RNA, liver protein, and sEV abundance, whereas the remaining proteins diverged at one or both regulatory transitions (Fig. 6D, S6B, E). sEV proteins exhibiting temporal regulation displayed disrupted regulatory layer propagation following hepatocyte *Bmal1* loss, consistent with the weak temporal correlation across molecular layers (Fig. 6B, S6B). These results suggest that, compared to circulating hepatokines, *Bmal1*-dependent regulation of sEV cargo tends to reflect the state of hepatic transcription and translation for that cargo.

### Conserved Temporal Regulation of Hepatokines and Clinical Implications

Hepatokines are utilized clinically as diagnostic tools and are being developed as therapies for metabolic disease. To determine whether temporal hepatokine regulation observed in mice is conserved in humans, we assessed the rhythmicity of the identified mouse hepatokines across independent human plasma circadian proteome datasets^11–13^ and identified nine *Bmal1*-dependent hepatokines with temporal features in both mice and humans (APOE, IGFBP4, B2M, ENTPD5, GRN, APOC3, CALR, F7, COL18A1) (Fig. 7A, B, S7A-C). Due to differences in proteomic depth across datasets, we considered proteins rhythmic if they were identified as such in at least two of the three human datasets. Peak timing of conserved rhythmic proteins generally occurred in the opposite circadian phase in humans, consistent with nocturnal versus diurnal physiology, with the exceptions of APOC3 and F7^51^.

**Figure 7:**
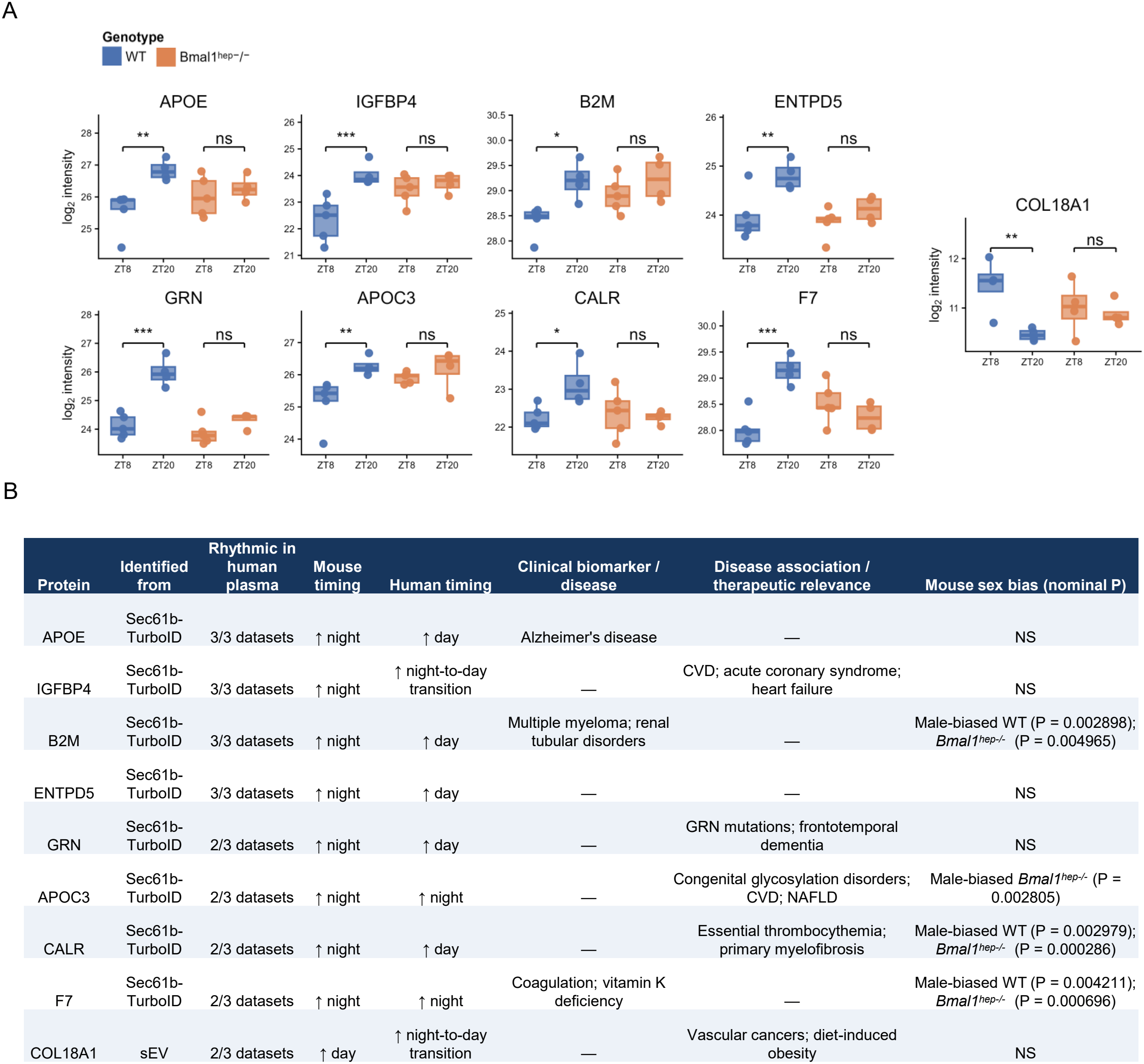
Conserved Temporal Hepatokines are Biomarkers and Therapeutic Targets in Humans. (A) Representative box plots of nine hepatokines identified as rhythmic in at least two of three human plasma proteomics datasets. All examples are in circulating hepatokines, except for COL18A1 which is from sEVs. Statistical significance reported as temporal contrast by limma. *P < 0.05, **P < 0.01, ***P < 0.001). ENTPD5 – ectonucleoside triphosphate diphosphohydrolase 5; GRN – granulin; CALR – calreticulin. (B) Summary of the nine conserved rhythmic hepatokines, indicating the dataset identified from, number of human datasets where the protein was determined rhythmic, temporal abundance patterns in mice and humans, in addition to diseases for which the respective protein serves as a biomarker as well as disease associations. Sexual dimorphism in these proteins is reported in each genotype with timepoints pooled, limma statistics are reported as the nominal P value across sexes within genotype.

Three of the conserved rhythmic hepatokines are established or emerging circulating biomarkers, including B2M, F7, and APOE. β2-microglobulin (B2M) is used clinically as a prognostic or staging biomarker in multiple myeloma. Coagulation factor VII (F7) is one of several factors used to assess coagulation disorders related to vitamin K deficiency, warfarin effects, and liver disease^53^. The APOE ε4 allele is the strongest common genetic risk factor for late-onset/sporadic Alzheimer’s disease, while circulating APOE is being investigated as a plasma biomarker^54^. Circadian variation in these proteins, two of which peak during the rest phase in humans, suggests that time of blood collection could influence diagnostic interpretation, especially when values fall close to the normal–abnormal cutoff.

A second group of conserved rhythmic hepatokines comprises current and developing therapeutic targets. APOC3 is targeted by antisense and siRNA-based therapies, with indications for familial chylomicronemia syndrome and phase 3 development for hypertriglyceridemia. Current approaches to treating progranulin (GRN)-deficient frontotemporal dementia aim to restore GRN through gene replacement^53^. Mutant forms of calreticulin (CALR) are being targeted with antibodies, vaccines, and other biologics to treat essential thrombocythemia and myelofibrosis^55^. Finally, COL18A1-derived endostatin, which we previously identified as a liver-derived hepatokine that temporally regulates metabolism in adipose tissue, has been leveraged therapeutically in vascular cancers for its antiangiogenic effects^56^. Circadian abundance of these target proteins may influence target availability, pharmacodynamic response, and optimal treatment timing, with potential chronotherapeutic opportunities to maximize target efficacy.

Additional conserved rhythmic hepatokines have mechanistic links to disease. IGFBP4 regulates insulin-like growth factor (IGF) bioavailability, and its cleavage by PAPP-A in atherosclerotic lesions and acute coronary syndromes generates circulating IGFBP4 fragments that have emerged as markers of cardiovascular risk^57,58^. In addition, ENTPD5 is an enzyme that supports tumor growth by maintaining ER protein-folding and N-glycosylation capacity for highly secretory cancer cells^59^. Circadian regulation of IGFBP4 and ENTPD5 raises the possibility that related, disease-relevant signaling may also vary temporally, providing a rationale to incorporate time-of-day effects into therapeutic development for these targets.

## Discussion

Here, we defined the temporal regulation of classically secreted circulating hepatokines and liver-derived sEV protein cargo across day and night, and their dependence on the hepatic clock and biological sex. We identified distinct temporal features of secreted proteins involved in diverse functions and uncovered multiple patterns of regulation across layers of gene expression in the liver and circulation. Our findings also highlight the relevance of temporally regulated hepatokines to human physiology and their potential importance as disease biomarkers and therapeutic targets.

Previous work indicates that the hepatic clock and feeding coordinates N-glycosylation to promote protein secretion during the late, active phase^9^. Consistent with this diurnal timing, we observed an active phase increase in the circulating abundance of hepatokines that was abolished with the loss of *Bmal1*. The dark-phase hepatokine signature was enriched for proteins involved in lipid-handling, immune function, and coagulation, with specific functions exhibiting temporal regulation rather than secretion as a whole. In contrast, time of day had minimal effects on sEV cargo, although a substantial subset of cargo proteins was regulated by *Bmal1*, either constitutively or in a phase-specific manner, indicating distinct patterns of clock control between classical and sEV-mediated protein secretion. Furthermore, the pathways affected were often distinct, with *Bmal1* regulating different aspects of lipid metabolism depending upon the secretion mechanism, including apolipoproteins through classical secretion and cholesterol biosynthetic proteins through sEVs. Hepatokines and sEV cargo also did not necessarily show anabolic or catabolic functions coordinated by *Bmal1*, suggesting that these secretory pathways involved in lipid metabolism may be regulated independently, depending on the mode of extracellular output.

Whether the circadian clock regulates hepatic extracellular vesicle release has not been systematically investigated, yet emerging evidence suggests temporal variation in EV abundance and properties across tissues and in circulation^60^, while rhythmic protein cargo has been described in tendon fibroblast-derived sEVs^10^.Here, we find that loss of hepatocyte *Bmal1* influences sEV protein cargo to a larger degree than time-of-day, with a remodeling of a subset of metabolic cargo proteins. Notably, the temporal distribution of *Bmal1*-dependent sEV cargo associated with cholesterol biosynthesis and fatty acid oxidation paralleled the established temporal organization of these pathways in the liver^46,61^. Concordantly, we identified canonical clock proteins in sEVs, which tracked with their well-characterized temporal abundance in the liver in vivo, and depended on intact hepatocyte *Bmal1*. These findings raise the possibility that sEV cargo may include temporal information or diurnal metabolic state indicators of the liver, although the functional implication of clock protein sEV cargo requires further investigation. Together, these findings suggest that by shaping sEV cargo, regulation by *Bmal1* in the liver may extend to sEV-mediated signaling, which is described to target skeletal muscle, pancreas, and adipose tissue^44,62^.

Circulating hepatokines and sEV cargo exhibited sexual dimorphism, consistent with previously reported sex differences in liver and plasma proteomes^47,48^. Sex more frequently modified the magnitude of temporal differences, rather than reversing directional changes, across the day and night. Loss of hepatocyte *Bmal1* modified sexual dimorphism of both secretion outputs, with less proteins exhibiting sexual dimorphism in sEVs from *Bmal1^hep-/-^* mice. Notably, in WT mice, sEVs and circulating hepatokines exhibited opposing patterns whereby male-biased proteins were decreased and increased, respectively. Concomitantly, similar patterns were observed in circulating hepatokines, but this was limited to specific proteins rather than as a global phenomenon. Relevant to systemic synchronization, SERPINA6 exhibited male-specific time-dependence that was lost in *Bmal1^hep-/-^* mice, suggesting sexual dimorphism in how the hepatocyte clock may influence glucocorticoid signaling, an important regulator of peripheral clocks and metabolism. In addition, we previously found that the temporal hepatokine endostatin modulated metabolic gene expression in adipose tissue primarily in females but not males, indicating that the signaling functions of temporal hepatokines can also differ by sex. Whether these sex differences in hepatic protein secretion arise from sex hormone-dependent regulation, intrinsic sex differences in hepatocyte biology, or a combination of both remains to be investigated.

Integration of matched liver RNA, liver protein, and secretion datasets revealed that regulation at one molecular layer does not uniformly correspond to regulation at the next. Although liver and sEV protein abundances exhibited a moderate correlation, this relationship was weaker when comparing changes across genotype and time of day. To quantify regulatory relationships across these molecular layers, we generated a concordance score that captured expected biological patterns, including strong concordance of constitutively secreted proteins like albumin and PLTP. sEV cargo showed greater cross-layer concordance than circulating hepatokines, particularly across genotype, suggesting that *Bmal1*-dependent changes in sEV cargo more frequently reflect upstream changes in hepatic gene expression. Conversely, many circulating hepatokines exhibited low concordance across time, suggesting that their temporal regulation occurs downstream of liver protein abundance, potentially at the level of turnover in the circulation. Together, these findings suggest that temporal regulation of circulating hepatokines involves mechanisms beyond changes in hepatic protein abundance, yet whether circadian regulation of hepatokine stability and clearance in the blood contributes to these patterns remains largely unexplored and warrants further investigation.

Many hepatokines are used as clinical biomarkers or are being developed as therapeutic targets, yet their temporal regulation is not normally considered despite known links between circadian biology and metabolic disease^37,63^. We identified nine hepatokines exhibiting temporal regulation in mice and rhythmicity in published human plasma proteomics datasets^11–13^, all of which were dependent on the hepatic clock. Most displayed opposing temporal phases between mice and humans, consistent with nocturnal versus diurnal physiology, respectively. Together, these findings highlight the clinical relevance of temporal hepatokines, with potential implications for the timing and interpretation of diagnostic biomarkers, therapeutic target availability and efficacy, and the development of chronotherapeutic strategies.

The approaches used in this study have certain technical limitations or tradeoffs. The ex vivo assay, while advantageous for purifying secreted sEVs of known liver origin, may not fully reflect liver-derived sEVs that subsequently enter the circulation. Although the number of circulating hepatokines quantified above background using the Sec61b-TurboID labeling approach is consistent with previous reports, the strength of this model in specifically identifying hepatocyte-derived proteins in the circulation of live animals comes at the cost of proteomic depth. Thus, hepatokines beyond the 200+ investigated here may be equally important or exhibit different patterns of regulation. Nevertheless, we anticipate that the general principles identified here may extend to other hepatokines, although additional validation is needed. Hepatokines and sEV cargo were sampled at ZT8 and ZT20, corresponding to phases of peak activation or repression of the molecular clock, respectively, and aligning with prior reports of feeding-regulated hepatic protein secretion during the late active phase ADDIN EN.JS.CITE ⍰^9^⍰. However, these time points may not capture all temporally regulated hepatokines. Thus, additional studies with higher temporal resolution are needed to fully characterize the rhythmic properties of hepatic protein secretion across the diurnal cycle, potentially including experiments in constant darkness to establish endogenous circadian rhythmicity. Despite these potential limitations, the current study provides a valuable resource for understanding the temporal regulation of hepatic protein secretion.

## Materials and Methods

### Animals

All animal studies were performed according to both institutional Animal Care and Use Committee (IACUC) policy as well as in accordance with the National Research Council’s Guide for the Care and Use of Laboratory Animals. For all mouse experiments, wild type (WT)—*Bmal1^flox/flox^*, *Alfp-*cre^0/0^; and *Bmal1* hepatocyte-specific knockout mice (*Bmal1*^hep-/-^)—*Bmal1^flox/flox^*, *Alfp-*cre^tg/0^ all on the C57BL/6J background strain were utilized. Male and female littermates between 12-15 wk were utilized for the primary experiments. Animals were entrained to standard light-dark or inverted light-dark schedules (12hr on, 12 off) for two weeks before collection/transduction. For all studies herein, animals were fed ad libitum. For RNA-seq, the animals were similarly matched from Series GSE304691 which contained 2 male and 2 female C57BL/6J mice with the same genotypes at six timepoints.

AAV8 Viral Transduction and biotin labeling

Animals were injected with 1 X 10^12^ viral particles diluted to a final volume of 100 ul in PBS by tail vein injection. Animals were then allowed to actively express virus for 4 days before 4 days of treatment of biotin in the drinking water. Per previous reports, biotin was diluted in the drinking water directly from the animal facility water to a final concentration of 0.33 mg/mL. To improve solubility of free biotin, DMSO was also added at a concentration of 1.96% vol/vol. All transduced animals were administered biotin water.

### Plasma Collection and Washing of Excess Biotin

Whole blood was collected via cardiac sanguination was collected using 1.3ml K3 EDTA (Starstedt, 41.1395.105)tubes, briefly shaken to mix EDTA and placed directly on ice. Whole blood was centrifuged at 4°C for 15 minutes at 1500g. Plasma was carefully collected from the supernatant fraction and stored at -80°C in 100 ul aliquots. For immunoprecipitation pulldown of biotinylated proteins, 100 µL of plasma samples were thawed on ice and washed to remove excess biotin. Briefly, the samples were diluted with 7.5 mL PBS and then concentrated 30X with 3 kDa centrifugal filter tubes (Amicon Ultra 15, cat no. UFC900396) at 4000g for 90 minutes at 4°C and repeated twice. The last biotin wash step used 5 mL of PBS and was concentrated to a final volume of 300 µL resulting in a 6,600X dilution and concentration.

### Immunoprecipitation of Biotinylated Proteins

Pulldown was performed using Dynabeads MyOne Streptavidin T1 bead slurry (Thermofisher, REF, 65601), whereby 200 µL bead slurry was washed with 1 mL of wash buffer (50 mM Tris-HCl, 150 mM NaCl, 0.1% SDS, 0.5% sodium deoxycholate, 1% NP-40, 1 mM EDTA, 1× HALT protease inhibitor, 5 mM trolox, 10 mM sodium azide and 10 mM sodium ascorbate) 2 times being sure not to remove precipitated beads between each magnetic precipitation step. The supernatant was removed, and the beads were resuspended in 100 µL wash buffer and combined with 300 µL of the diluted and washed plasma samples. This was incubated overnight followed by a rapid wash procedure which involved 1 mL wash buffer followed by 1mL of 1M KCL, 0.1M Na_2_CO_3_, and 2M Urea in 10 mM Tris-HCl sequentially all within 2-3 minutes. Samples were quickly washed in 2X washing buffer and either beads were frozen at -80°C directly, or a subset were eluted to test immunoprecipitation by western blotting.

### Mass spectrometry (On-bead Digestion) of Circulating Biotinylated Hepatokines

TurboID samples (on beads) were randomized for sample preparation and mass spectrometry analysis. Beads were washed twice with 50 mM ammonium bicarbonate, incubated in 8 M urea, and then proteins were reduced with tris(2-carboxyethyl)phosphine hydrochloride (TCEP) and alkylated in the dark with iodoacetamide. After quenching with dithiothreitol, beads were mixed with 10% SDS in 50 mM triethylammonium bicarbonate (TEAB) and applied to S-Traps minis (ProtiFi) for tryptic digestion [sequencing grade (Promega); 37 °C, 2 hr]. Peptides were eluted from each S-Trap with 0.2% formic acid in 50% aqueous acetonitrile and taken to dryness in a SpeedVac (Thermo Fisher Scientific) vacuum concentrator. Dried peptides were reconstituted in starting HPLC mobile phase (3% B, see below).

The digests were analyzed by capillary HPLC-electrospray ionization data-independent acquisition mass spectrometry (DIA-MS) on a Thermo Scientific Orbitrap Exploris 480. On-line separation was accomplished with a Vanquish Neo UHPLC system (Thermo Scientific): column, PepSep (Bruker; ReproSil C18, 15 cm x 150 µm, 1.9 µm beads); mobile phase A, 0.5% acetic acid (HAc)/0.005% trifluoroacetic acid (TFA) in water; mobile phase B, 90% acetonitrile/0.5% HAc/0.005% TFA/9.5% water; gradient 3 to 42% B in 60 min; flow rate, 0.4 μl/min. A pool was made of equal aliquots of all experimental samples (i.e., not including the GFP blank controls). Five µl portions of the pools were analyzed using three stages of gas-phase fractionation (400–600 m/z; 600–800 m/z; 800–1000 m/z) and 4-m/z windows (30k resolution for precursor and product ion scans). The resulting three data files were used to create an empirically-corrected DIA chromatogram library^67^ by searching against a Prosit-generated predicted spectral library^68^ based on the UniProt mouse reference database [UniProt_Mouse_ref 10090_20220216 (21,986 sequences; 11,739,283 residues)] and a database of common contaminants [with no bovine serum proteins included; Contaminants_minus_Bos_taurus 20120713_20210211 (124 sequences; 62,564 residues)]. Equal volumes of the digests of the individual experimental samples were injected and separated using the same HPLC conditions as described above for generation of the chromatogram library. MS data for the experimental samples were acquired using 8-m/z windows (400–1000 m/z; staggered; 30k resolution for precursor and product ion scans) and searched against the chromatogram library. Scaffold DIA (v4.2.2; Proteome Software) was used for all DIA-data processing: fixed modification, cysteine carbamidomethylation; proteolytic enzyme, trypsin with one missed cleavage allowed; peptide mass tolerance, ±10.0 ppm; fragment mass tolerance, ±10.0 ppm; charge states, 2+ and 3+; peptide length, 6–30. Peptides identified in each sample were filtered by Percolator^69^ to achieve a maximum FDR of 1%. Individual search results for cells and secretome were separately combined and peptide identifications were assigned posterior error probabilities and filtered to an FDR threshold of 1% by Percolator^69^ . Peptide quantification was performed by Encyclopedia^67^ based on the three to five highest quality fragment ions. Only peptides that were exclusively assigned to a protein were used for relative quantification.

### Quantification of Plasma Biotin Concentrations

Plasma sample preparation

Plasma samples (20 µl) were added to 1.5 ml centrifuge tubes, followed by mixing of stable isotope labeled 2,2,3,3-d4-Biotin as internal standard (LCG Standards, Manchester, NH, 10 µl of 100 nM) and methanol (180 µl) for extraction. The mixture was vortexed for 10 sec and centrifuged at 15,000g for 10 min. The supernatant was collected and filtered with a cellulose acetate spin filter. The filtrate was kept at 4°C for 2h and centrifuged again at 15,000g for 10 min. The supernatant was collected for LC-MS analysis.

LC-MS analysis

Quantification of plasma biotin concentrations was performed using a HPLC system (SHIMADZU, SCL-40) coupled to a Turbo V Electrospray ionization (ESI) source and a Triple Quad 7500 Mass Spectrometer (SCIEX). The supernatant from plasma preparation (5 µl) was injected and separated by a Kinetex F5 100 A column (2.5 µm, 2.1×150 mm, Phenomenex Torrance, CA). Mobile phase A was prepared with 0.1% formic acid in water (LC-MS grade) and mobile phase B was 0.1% formic acid in acetonitrile (LC-MS grade). Samples were run at the flow rate of 0.15 ml/min with column temperature of 25°C. The ESI source parameters were set as the following: curtain gas at 40 psi, collision activated dissociation at 9, source temperature at 350°C, nebulizing gas at 30 psi, heating gas at 50 psi, and ion spray voltage at 1600 V in positive ionization mode. The analyst software from SCIEX was used to operate the LC-MS instrument and acquire data. Ratios of the peak areas of plasma biotin to the internal standard of d4-Biotin were used to calculate plasma biotin concentrations.

### Ex Vivo preparation and sEV Isolation

The ex vivo method has been described previously, in short, we perfuse the liver with PBS, remove a small ∼100 mg pieces, and oxygenate in chemically-defined CHO media for 45 minutes at 37°C^15^. After incubation, the secreted fraction supernatant is collected. For EV isolation, the supernatant was collected, centrifuged at 2000g for 5 minutes to remove cellular debris, and the supernatant was collected. sEVs were then gently sonicated at 3X at low power for 10s each in the Bioruptor Pico sonication device (Diagenode). 2 parts supernatant to 1 part exosome isolation media (Invitrogen, 44-783-59) were combined, gently mixed together, and incubated overnight at 4°C. Subsequently, the EV’s were centrifuged for 1 hour at 10,000g to pellet the precipitated EV’s. The EV pellet was then washed with 1 mL PBS, and centrifuged again for 1 hour at 10,000g. The EV’s were then resuspended in the appropriate media for downstream analyses.

### Dynamic light scattering (DLS)

Extracellular vesicles (EVs) were resuspended in 30 μL of PBS and diluted 1:100 in PBS prior to DLS measurements. The instrument (DynaPro NanoStar) was switched on 30 min prior to measurements to allow for temperature stabilization. Between measurements, cuvettes were cleaned with soap, deionized water, and 70% ethanol and thoroughly dried with compressed air. Purified ubiquitin was used as a positive control to verify instrument settings, yielding the expected hydrodynamic radius of 1.6–1.8 nm. DLS measurements were performed at 25°C using a laser wavelength of 663.87 nm and a laser power setting of 25%. Samples were equilibrated for 5 min prior to measurement. The lower and upper peak radius cutoffs were set to 0.5 and 5,000 nm, respectively, with an automatic attenuation time limit of 60 s. Size distribution percentiles (D10, D50, and D90) and polydispersity were calculated using the instrument software.

### Cryo-EM

Gentle sonication of the EV’s reconstituted in PBS was performed using the Diagenode Bioruptor at the ultra-low setting for 10 seconds and repeated three times. 3 µL of the EV’s were applied to lacey carbon grids (4-6 nm thick on 300 mesh Gold grid, Catalog No. 50-193-1309, Electron Microscopy Sciences). These were glow discharged at 20 mAfor 30 s using the Quorum EMS. Vitrification of grids was performed using the Vitrobot Mark IV (Thermofisher Scientific) held at 8°C and 100% humidity. The blot force and blot time was calibrated experimentally to 0 and 2 s respectively. Samples were then plunge frozen into liquid ethane. The data was collected at 200 kV on the Glacios cryo-transmission electron microscope equipped with a Falcon IV camera and Selectris energy filter with a slit width of 10 eV at the University of Texas Health San Antonio Cryo-EM Facility. Imaging was acquired using ThermoFisher Scientific’s EPU software. The total dose was 53 e-/Å2, with a -2 nm defocus. Micrographs were recorded at either 130,000X or 63,000X with a pixel size of 0.19 nm and 0.15 nm, respectively. In all, 100 non-overlapping micrographs were taken to confirm size and morphology of the sEV preparations.

### Multi-omic Integrative Analysis

Data from liver proteomics from a previous study with matched circadian timing in WT and *Bmal1^hep-/-^* mice was integrated with the proteomics generated herein. Additionally, RNA-seq data was acquired from Series GSE304691. We integrated both a sampling time of two and six hours advanced from our proteomics studies because of previous reports showing lags between RNA expression rhythms and protein expression. The two hour advanced samples were selected after empirical comparison of the expected gene expression patterns between WT and *Bmal1^hep-/-^* as well as temporal differences in clock output genes. These datasets were integrated by gene name and accession number using the limma results for each biological layer run independently. This resulted in a master table (supplemental table) which contained the logFC for each biological contrast as well as the FDR for each protein as well as information regarding the overlap across molecular layer. Since limma was run on log2transformed raw intensity or reads, all data was treated similarly, and no additional normalization was applied. Correlations across molecular layers were assessed using Spearman rank correlation with a two-sided test of the null hypothesis that ρ = 0, nominal P values are reported for each scatter plot.

Concordance Score

Modality effects were weighted by statistical support as log2FC × √min(−log10[FDR], 5). Pairwise concordance between adjacent layers was defined as the sign agreement between weighted effects multiplied by the smaller absolute weighted effect. Output-specific concordance was defined as the smaller positive concordance across the RNA–liver and liver–extracellular ouput edge scores, such that concordance required directional agreement from RNA to extracellular output (e.g. RNA to Liver and Liver to sEVs). In this case, a score of zero indicates a failure for maintaining directional concordance across layers, and the higher positive scores indicate supporting propagation from RNA across to extracellular output. sEV and TurboID concordance scores were calculated separately.

Functional Enrichment Analysis

For the liver-derived plasma proteome, gene ontology analysis with Database for Annotation, Visualization, and Integrated Discovery (DAVID) as the homogenous nature of the hepatocyte-derived plasma proteome reduced power to perform Reactome pathway over-representation analysis (ORA). All pathway analysis for turboID data was extracted from GOTERM_DIRECT charts across each comparison, and all contrasts presented can be found in Supplementary Table 2. Alternatively, Reactome pathway ORA was employed for the sEV proteome. Gene set enrichment analysis (GSEA) was used for abundance-ranked comparisons. To reduce redundancy across pathways, terms with gene sets with over 70% overlap were grouped, and representative terms were selected based on the biological specificity and significance. Original pathways, enrichment statistics, and contributing proteins are provided in Supplementary Table 2.

## Data Availability

Proteomics data deposition to ProteomeXchange is in process.

## Supporting information

"C:\Users\pherf\Documents\TurboID.Bmalhep.analysis\turboID_v3\Manuscript Files\Manuscript.Supplemental.Figures.CL.11.22.26.sub.ready.pdf"

## Acknowledgements

Cryo-EM screening and initial data collection was conducted at the UT Health San Antonio Cryo-EM Facility on a Glacios TEM equipped with a Falcon IV camera and Selectris energy filter which were purchased with the support of UT STARs awards 402-1288 (P.S) and 402-1317 (S.K.O.). For proteomics support, we thank the UAMS IDeA National Resource for Quantitative Proteomics (NIH/NIGMS grant R24GM137786) and the San Antonio Institutional Mass Spectrometry Laboratory (UTHSCSA), with expert technical assistance of Sammy Pardo and Dana Molleur, under the direction of Susan T. Weintraub, Ph.D, and Min Kyu Kim, Ph.D. The San Antonio Institutional Mass Spectrometry Laboratory is supported in part by NIH grant S10 OD030371-01A1 (S.T. Weintraub, for Orbitrap Exploris 480). The Koronowski lab is supported by the NIGMS under award number R35GM1501618, the Max and Minnie Tomerlin Voelcker Fund, and the American Heart Association (25CDA1451928). Christopher Litwin is supported by the NIDDK under award number F31DK143733.

## Declaration of Interests

The authors declare no competing interests.

During the preparation of this work, the author(s) used ChatGPT for grammatical clarity and assistance in writing code for computational analysis. The author(s) reviewed and edited the output as needed and take full responsibility for the content of the published article.

