## Supplementary material for "Temporal regulation of circulating hepatokines and liver-derived small extracellular vesicle cargo identified by comparative proteomics": "C:\Users\pherf\Documents\TurboID.Bmalhep.analysis\turboID_v3\Manuscript Files\Manuscript.Supplemental.Figures.CL.11.22.26.sub.ready.pdf": Manuscript.Supplemental.Figures.CL.11.22.26.sub.ready.pdf

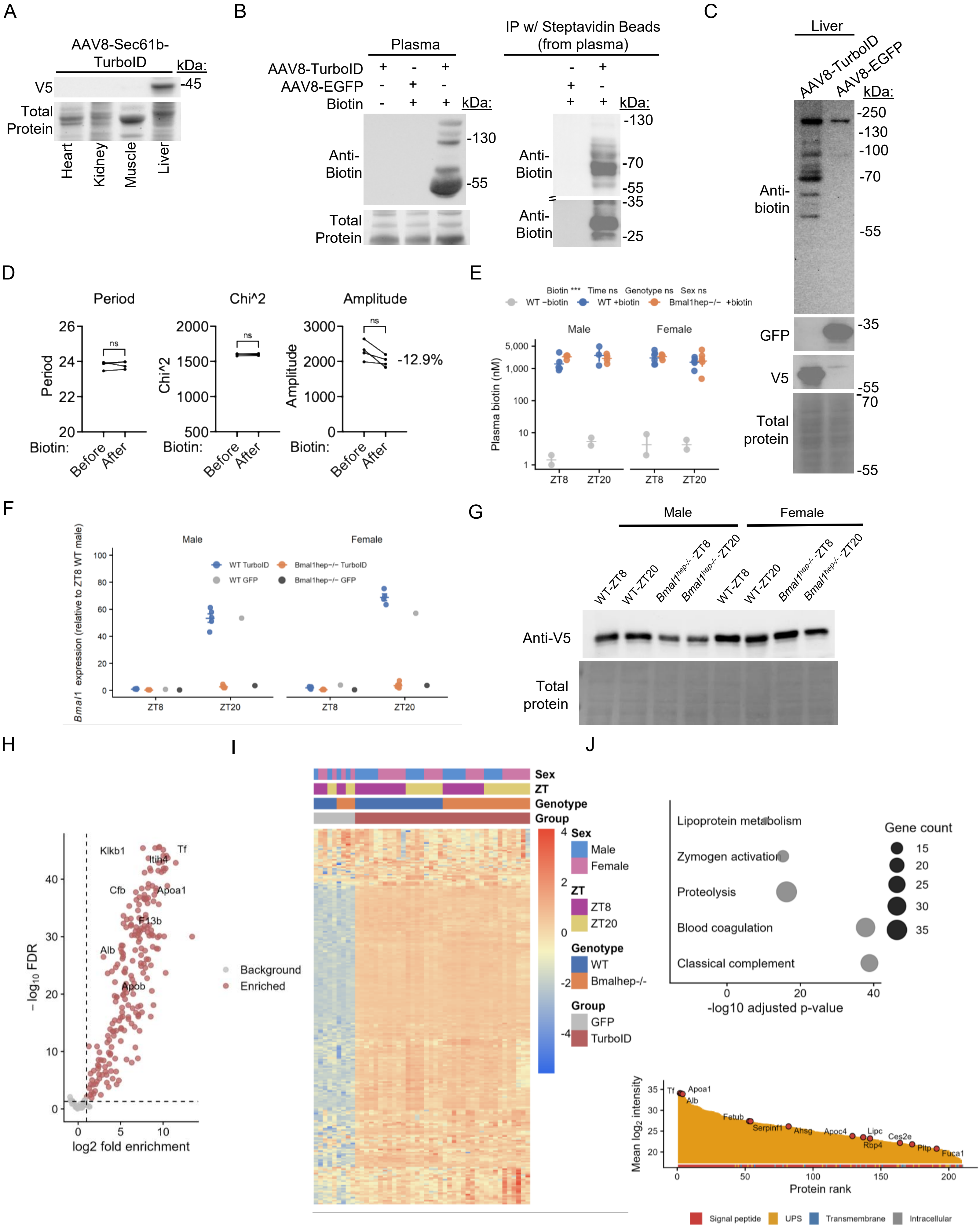

A
AAV8-Sec61b-TurboID
kDa:
V5
-45
Total Protein
Heart
Kidney
Muscle
Liver

B
Plasma
AAV8-TurboID + - +
AAV8-EGFP - + -
Biotin - + +
kDa:
Anti-Biotin
-130
-55
Total Protein
IP w/ Steptavidin Beads (from plasma)
- +
+ -
+ +
kDa:
Anti-Biotin
-130
-70
-55
Anti-Biotin
-35
-25

C
Liver
AAV8-TurboID
AAV8-EGFP
kDa:
Anti-biotin
-250
-130
-100
-70
-55
GFP
-35
V5
-55
Total protein
-70
-55

D
Period
Period
26
24
22
20
ns
Biotin:
Before
After
Chi^2
Chi^2
2000
1500
1000
500
ns
Biotin:
Before
After
Amplitude
Amplitude
3000
2000
1000
0
ns
-12.9%
Biotin:
Before
After

E
Biotin *** Time ns Genotype ns Sex ns
WT −biotin
WT +biotin
Bmal1hep−/− +biotin
Male
Female
Plasma biotin (nM)
5,000
1,000
100
10
1
ZT8
ZT20
ZT8
ZT20

F
Bmal1 expression (relative to ZT8 WT male)
Male
Female
WT TurboID
Bmal1hep−/− TurboID
WT GFP
Bmal1hep−/− GFP
100
80
60
40
20
0
ZT8
ZT20
ZT8
ZT20

G
Male
Female
WT-ZT8
WT-ZT20
$Bmal1^{hep-/-}$-ZT8
$Bmal1^{hep-/-}$-ZT20
WT-ZT8
WT-ZT20
$Bmal1^{hep-/-}$-ZT8
$Bmal1^{hep-/-}$-ZT20
Anti-V5
Total protein

H
$-\log_{10}$ FDR
40
30
20
10
0
Klkb1
Tf
Itih4
Cfb
Apoa1
F13b
Alb
Apob
0
5
10
log2 fold enrichment
Background
Enriched

I
Sex
ZT
Genotype
Group
4
2
0
-2
-4
Sex
Male
Female
ZT
ZT8
ZT20
Genotype
WT
Bmalhep-/-
Group
GFP
TurboID

J
Lipoprotein metabolism
Zymogen activation
Proteolysis
Blood coagulation
Classical complement
0
20
40
-log10 adjusted p-value
Gene count
15
20
25
30
35
Mean $\log_2$ intensity
35
30
25
20
Tf
Apoa1
Alb
Fetub
Serpinf1
Ahsg
Apoc4
Lipc
Rbp4
Ces2e
Pltp
Fuca1
0
50
100
150
200
Protein rank
Signal peptide
UPS
Transmembrane
Intracellular

### Figure S1 Enrichment Validation of Liver-derived Plasma Proteins

(A) Western blot analysis of V5 in heart, kidney, muscle and liver and total protein by ponceau. (B) Left - Western blot of plasma from mice transduced with either AAV8-TurboID with or without biotin administration along with AAV8-GFP with biotin (background control) probed with anti-biotin. Right - anti-biotin blotting is shown in the eluted plasma following streptavidin pulldown in both AAV8-TurboID and background (GFP) controls. (C) Liver labeling and anti-biotin, anti-V5, and anti-GFP antibodies probing livers from AAV8-TurboID and AAV8-GFP transduced mice ($n = 4$). (D) Period, Chi-squared and amplitude of locomotor activity from mice entrained in a 12h:12h light-dark cycle before and after biotin treatment ($n = 4$ mice total, 1 GFP per genotype, and 2 WT TurboID), paired t-test. (E) Targeted LC/MS analysis of biotin concentrations in the plasma of all mice administered biotin and used for primary analysis ($n = 2$ WT – biotin, $n$ = 3-6 per group + biotin), three-way ANOVA, ***$P < 0.001$. (F) qPCR of *Bmal1* expression in livers of all samples ($n = 47$ samples total from livers of mice in TurboID study) (G) Representative anti-V5 blotting across all experimental conditions ($n$ = 4-6 per group in TurboID groups and $n = 1$ for GFP). (H) Volcano plot of enrichment (FDR > 0.05 and log2FC > 1) (I) Enrichment heatmaps representing log2FC of proteins compared to background control. (J) DAVID GO enrichment of enriched proteins and log rank abundance plots color-coded by Outcyte prediction on x-axis.

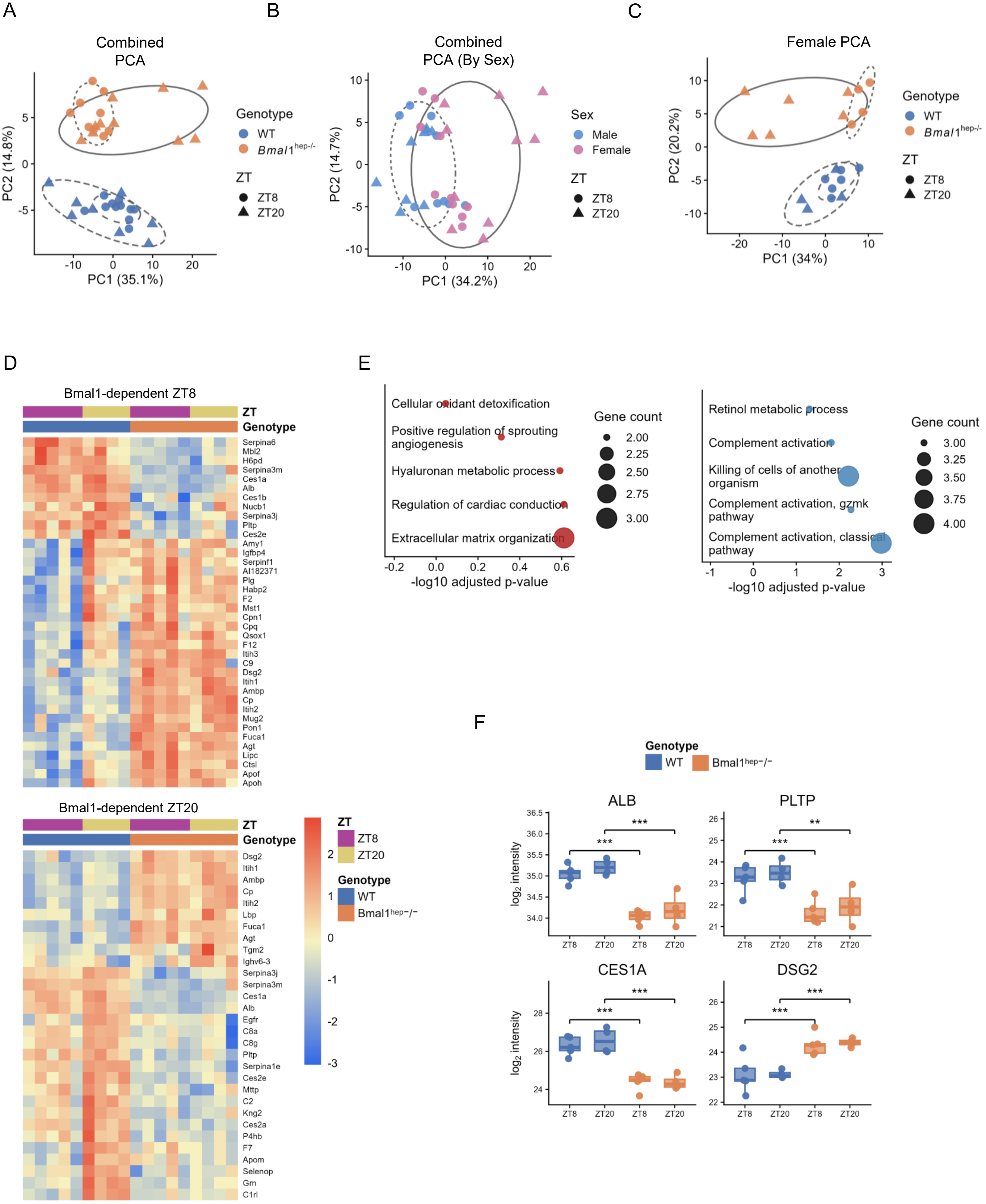

A
Combined PCA
PC2 (14.8%)
5
0
-5
-10
0
10
20
PC1 (35.1%)
Genotype
WT
*Bmal1*$^{hep-/-}$
ZT
ZT8
ZT20

B
Combined PCA (By Sex)
PC2 (14.7%)
10
5
0
-5
-10
-10
0
10
20
PC1 (34.2%)
Sex
Male
Female
ZT
ZT8
ZT20

C
Female PCA
PC2 (20.2%)
10
5
0
-5
-10
-20
-10
0
10
PC1 (34%)
Genotype
WT
*Bmal1*$^{hep-/-}$
ZT
ZT8
ZT20

D
Bmal1-dependent ZT8
ZT
Genotype
Serpina6
Mbl2
H6pd
Serpina3m
Ces1a
Alb
Ces1b
Nucb1
Serpina3j
Pltp
Ces2e
Amy1
Igfbp4
Serpinf1
AI182371
Plg
Habp2
F2
Mst1
Cpn1
Cpq
Qsox1
F12
Itih3
C9
Dsg2
Itih1
Ambp
Cp
Itih2
Mug2
Pon1
Fuca1
Agt
Lipc
Ctsl
Apof
Apoh

Bmal1-dependent ZT20
ZT
Genotype
Dsg2
Itih1
Ambp
Cp
Itih2
Lbp
Fuca1
Agt
Tgm2
Ighv6-3
Serpina3j
Serpina3m
Ces1a
Alb
Egfr
C8a
C8g
Pltp
Serpina1e
Ces2e
Mttp
C2
Kng2
Ces2a
P4hb
F7
Apom
Selenop
Grn
C1rl
2
1
0
-1
-2
-3
ZT
ZT8
ZT20
Genotype
WT
Bmal1$^{hep-/-}$

E
Cellular oxidant detoxification
Positive regulation of sprouting angiogenesis
Hyaluronan metabolic process
Regulation of cardiac conduction
Extracellular matrix organization
-0.2
0.0
0.2
0.4
0.6
-log10 adjusted p-value
Gene count
2.00
2.25
2.50
2.75
3.00

Retinol metabolic process
Complement activation
Killing of cells of another organism
Complement activation, gzmk pathway
Complement activation, classical pathway
-1
0
1
2
3
-log10 adjusted p-value
Gene count
3.00
3.25
3.50
3.75
4.00

F
Genotype
WT
Bmal1$^{hep-/-}$

ALB
$log_2$ intensity
36.5
36.0
35.5
35.0
34.5
34.0
***
***
ZT8
ZT20
ZT8
ZT20

PLTP
26
25
24
23
22
21
***
**
ZT8
ZT20
ZT8
ZT20

CES1A
$log_2$ intensity
28
26
24
***
***
ZT8
ZT20
ZT8
ZT20

DSG2
26
25
24
23
22
***
***
ZT8
ZT20
ZT8
ZT20

### Figure S2: Influence of Hepatic *Bmal1* on Circulating Hepatokines

(A) PCA of all samples combined (n = 4-6 mice per group) including males/females, ZT8/ZT20, and WT/$Bmal1^{hep-/-}$. (B) PCA of all samples combined with color-coding for sex. (C) PCA of female-mice only. (D) Heatmaps of *Bmal1*-dependent proteins at ZT8 (top) or at ZT20 (bottom). (E) DAVID GO enrichment for biological function for *Bmal1*-dependent proteins either increased at ZT20 (left) or decreased at ZT20 (right) in $Bmal1^{hep-/-}$ plasma. (F) Individual protein box plots for circulating hepatokines that are *Bmal1*-dependent at both timepoints. Statistical significance was determined by contrasting genotype at either timepoint with limma. **$P < 0.01$, ***$P < 0.001$. ALB – albumin; PLTP – phospholipid transfer protein; CES1A – carboxylesterase 1A; DSG2 – desmoglein-2.

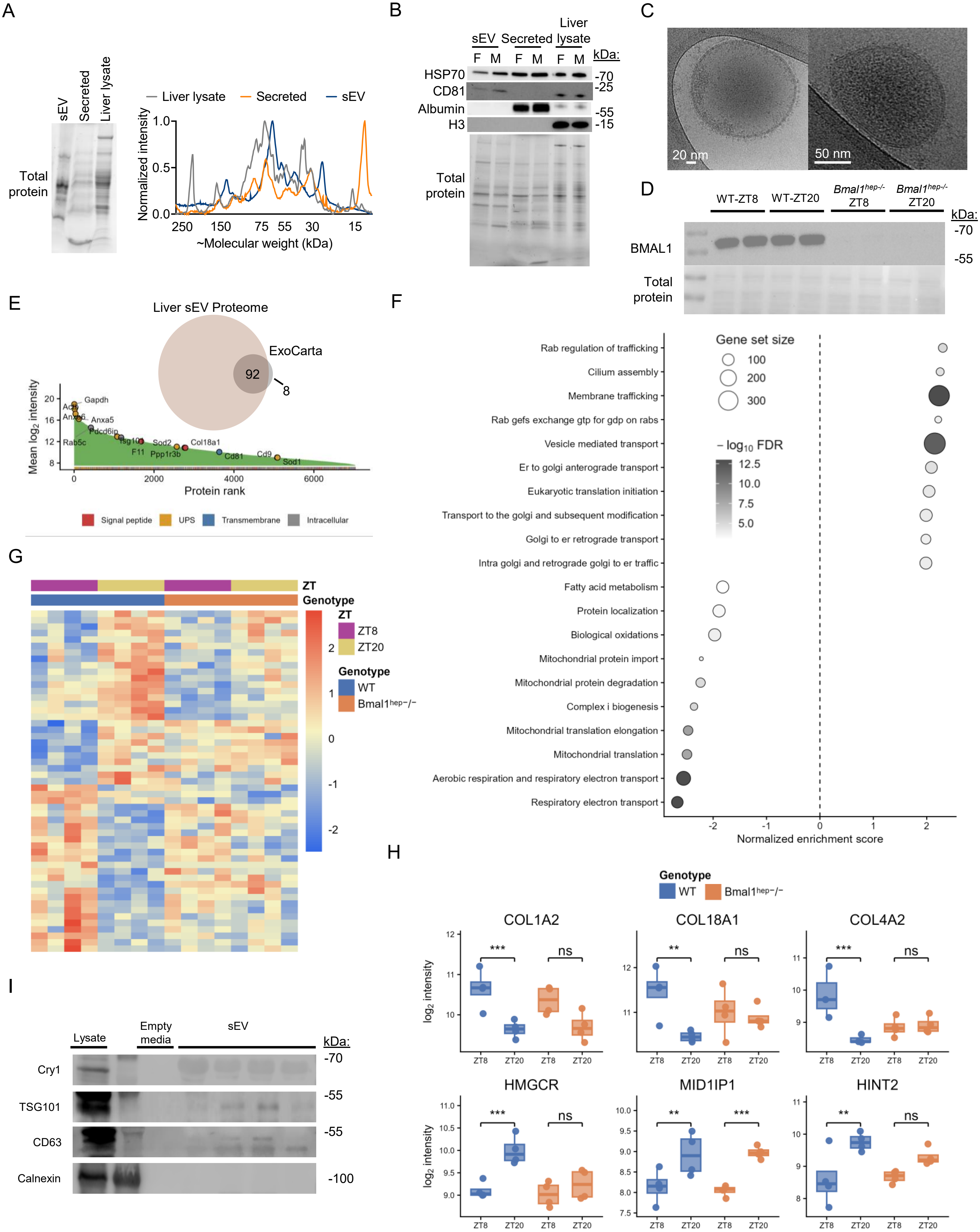

A
sEV
Secreted
Liver lysate
Total protein
Liver lysate
Secreted
sEV
Normalized intensity
1.0
0.5
0.0
250 150 75 55 30 15
~Molecular weight (kDa)
B
sEV
Secreted
Liver lysate
F M F M F M
kDa:
HSP70 -70
CD81 -25
Albumin -55
H3 -15
Total protein
C
20 nm
50 nm
D
WT-ZT8
WT-ZT20
$Bmal1^{hep-/-}$ ZT8
$Bmal1^{hep-/-}$ ZT20
kDa:
BMAL1
-70
-55
Total protein
E
Liver sEV Proteome
ExoCarta
92
8
Mean $\log_2$ intensity
20
16
12
8
Gapdh
Actb
Anxa6
Anxa5
Rab5c
Pdcd6ip
Tsg101
F11
Sod2
Ppp1r3b
Col18a1
Cd81
Cd9
Sod1
0 2000 4000 6000
Protein rank
Signal peptide
UPS
Transmembrane
Intracellular
F
Rab regulation of trafficking
Cilium assembly
Membrane trafficking
Rab gefs exchange gtp for gdp on rabs
Vesicle mediated transport
Er to golgi anterograde transport
Eukaryotic translation initiation
Transport to the golgi and subsequent modification
Golgi to er retrograde transport
Intra golgi and retrograde golgi to er traffic
Fatty acid metabolism
Protein localization
Biological oxidations
Mitochondrial protein import
Mitochondrial protein degradation
Complex i biogenesis
Mitochondrial translation elongation
Mitochondrial translation
Aerobic respiration and respiratory electron transport
Respiratory electron transport
Gene set size
100
200
300
$-\log_{10}$ FDR
12.5
10.0
7.5
5.0
-2 -1 0 1 2
Normalized enrichment score
G
ZT
Genotype
2
1
0
-1
-2
ZT
ZT8
ZT20
Genotype
WT
$Bmal1^{hep-/-}$
H
Genotype
WT
$Bmal1^{hep-/-}$
COL1A2
$\log_2$ intensity
12
11
10
***
ns
ZT8 ZT20 ZT8 ZT20
COL18A1
12
11
**
ns
ZT8 ZT20 ZT8 ZT20
COL4A2
11
10
9
***
ns
ZT8 ZT20 ZT8 ZT20
HMGCR
$\log_2$ intensity
11.0
10.5
10.0
9.5
9.0
***
ns
ZT8 ZT20 ZT8 ZT20
MID1IP1
10.0
9.5
9.0
8.5
8.0
7.5
**
***
ZT8 ZT20 ZT8 ZT20
HINT2
11
10
9
8
**
ns
ZT8 ZT20 ZT8 ZT20
I
Lysate
Empty media
sEV
kDa:
Cry1 -70
TSG101 -55
CD63 -55
Calnexin -100

### Figure S3: Time and BMAL1-dependent sEV Proteomic Signature

**(A)** Stain-free SDS gel of sEV and secreted fractions compared to the liver lysate (left). Quantification of normalized intensity across molecular weight of each sample type (representative images of three independent replicates). (B) HSP70, CD81, albumin, and H3 western blotting in males and females across all three sample types (representative of three independent replicates). (C) Representative of CryoEM images at 63,000X (left) and 130,000X (right). (D) Representative western blot of BMAL1 in livers from WT and $Bmal1^{hep-/-}$ mice at ZT8 and ZT20 (n = 4 mice per group). (E) Venn diagram (top of number of proteins detected in ExoCarta top 100 database). Log rank plot of mean abundance in proteins detected in sEVs color-coded by Outcyte classification on x-axis. (F) Reactome ORA enrichment of liver-derived sEV proteomics against the liver proteome. (G) Heatmap of all time-dependent proteins in WT ($P < 0.01$, log2FC > 0.585). (H) Representative box plots of time-dependent sEV proteins in WT. Statistical significance reported as temporal contrasts from limma. **$P < 0.01$, ***$P < 0.001$. COL1A2 - Collagen alpha-2(I) chain; COL18A1 – Collagen alpha-18(1) chain’ COL4A2 – Collagen alpha-4(2) chain; HMGCR - 3-hydroxy-3-methylglutaryl-coenzyme A reductase; MID1IP1 - Mid1-interacting protein 1; HINT2 - Histidine triad nucleotide-binding protein 2, mitochondrial (I) Western blot showing independent validation of clock proteins in sEV’s isolated by ultracentrifugation from AML12 hepatocytes (n = 4 independent sEV isolation preparations). CRY1 - Cryptochrome circadian regulator 1; TSG101 - tumor susceptibility gene 101; CD63 – cluster of differentiation 63.

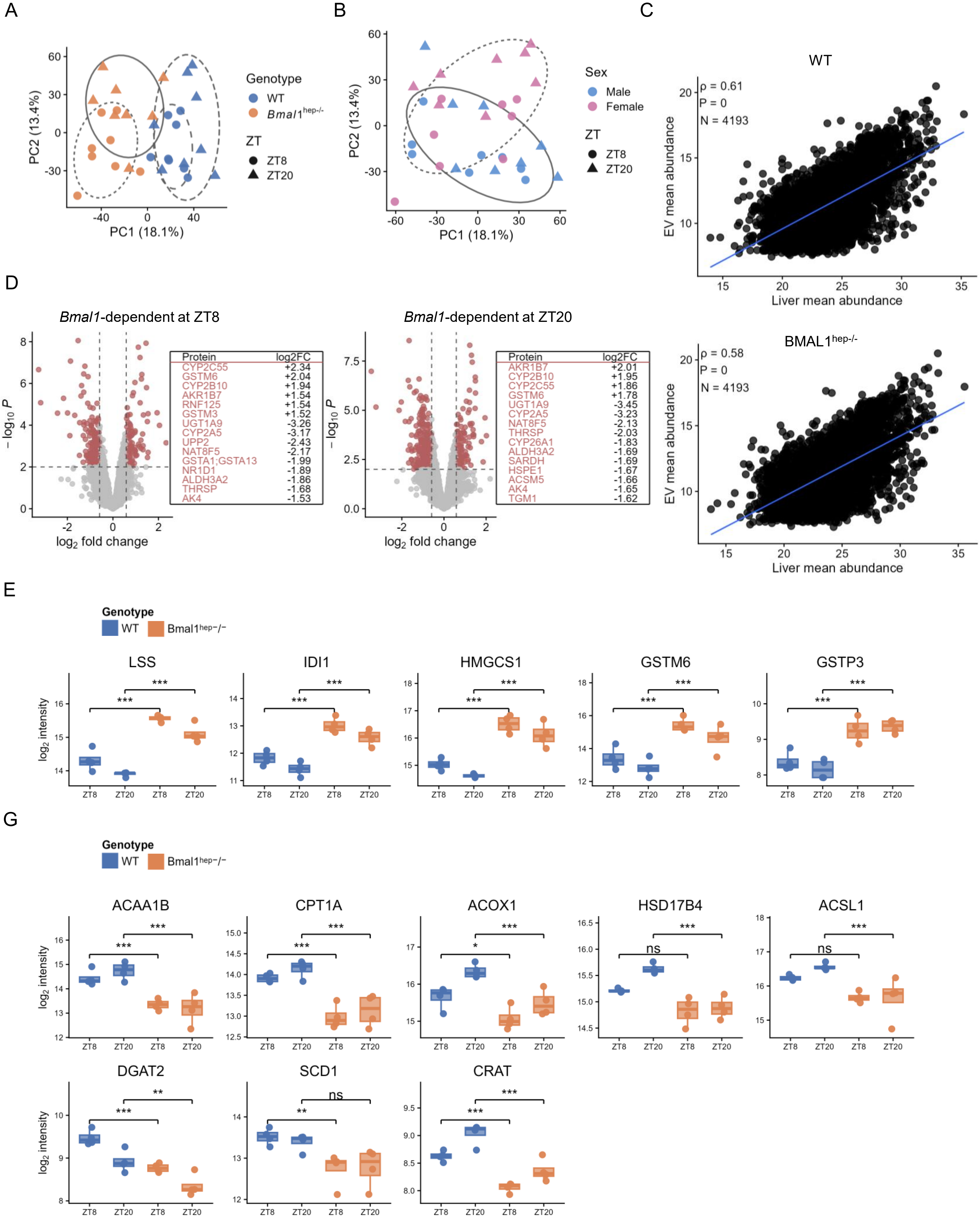



| Protein | log2FC |
| --- | --- |
| CYP2C55 | +2.34 |
| GSTM6 | +2.04 |
| CYP2B10 | +1.94 |
| AKR1B7 | +1.54 |
| RNF125 | +1.54 |
| GSTM3 | +1.52 |
| UGT1A9 | -3.26 |
| CYP2A5 | -3.17 |
| UPP2 | -2.43 |
| NAT8F5 | -2.17 |
| GSTA1;GSTA13 | -1.99 |
| NR1D1 | -1.89 |
| ALDH3A2 | -1.86 |
| THRSP | -1.68 |
| AK4 | -1.53 |



| Protein | log2FC |
| --- | --- |
| AKR1B7 | +2.01 |
| CYP2B10 | +1.95 |
| CYP2C55 | +1.86 |
| GSTM6 | +1.78 |
| UGT1A9 | -3.45 |
| CYP2A5 | -3.23 |
| NAT8F5 | -2.13 |
| THRSP | -2.03 |
| CYP26A1 | -1.83 |
| ALDH3A2 | -1.69 |
| SARDH | -1.69 |
| HSPE1 | -1.67 |
| ACSM5 | -1.66 |
| AK4 | -1.65 |
| TGM1 | -1.62 |

### Figure S4: Additional Characterization of BMAL1-dependent sEV Protein Cargo

(A) PCA of combined males and females colored by genotype, and (B) sex. (C) Correlation scatterplots of liver and sEV mean abundance in WT (top) and $Bmal1^{hep-/-}$(bottom). Spearman's rank correlation coefficient ($\rho$) and corresponding nominal *P* values are shown. (D) Volcano plots of log2FC across genotype at ZT8 (left) or ZT20 (right) accompanied by tables of the top 15 proteins by the absolute value of their log2FC (grey = non-significant, and red = significant ($P < 0.01$, log2FC $> 0.585$). (E) Additional BMAL1-dependent proteins that are increased or (G) decreased at both timepoints. Statistical reporting across genotype at both timepoints (*$P < 0.01$, **$P < 0.001$, ***$P < 0.0001$). LSS – lanosterol synthase; IDI1 - isopentenyl-diphosphate Delta-isomerase 1; HMGCS1 - 3-hydroxy-3-methylglutaryl-coenzyme A synthase 1; GSTM6 – glutathione S-transferase mu 6; GSTP3 – glutathione S-transferase pi 3; ACAA1B – acetyl-CoA acetyltransferase 1B; CPT1A – carnitine O-palmitoyltransferase 1A ; ACOX1 - peroxisomal acyl-coenzyme A oxidase 1; HSD17B4 - hydroxysteroid (17-beta) dehydrogenase 4; ACSL1 – long-chain-fatty-acid--CoA ligase 1; DGAT2 - diacylglycerol O-acyltransferase 2; SCD1 - stearoyl-Coenzyme A desaturase 1; CRAT - carnitine O-acetyltransferase.

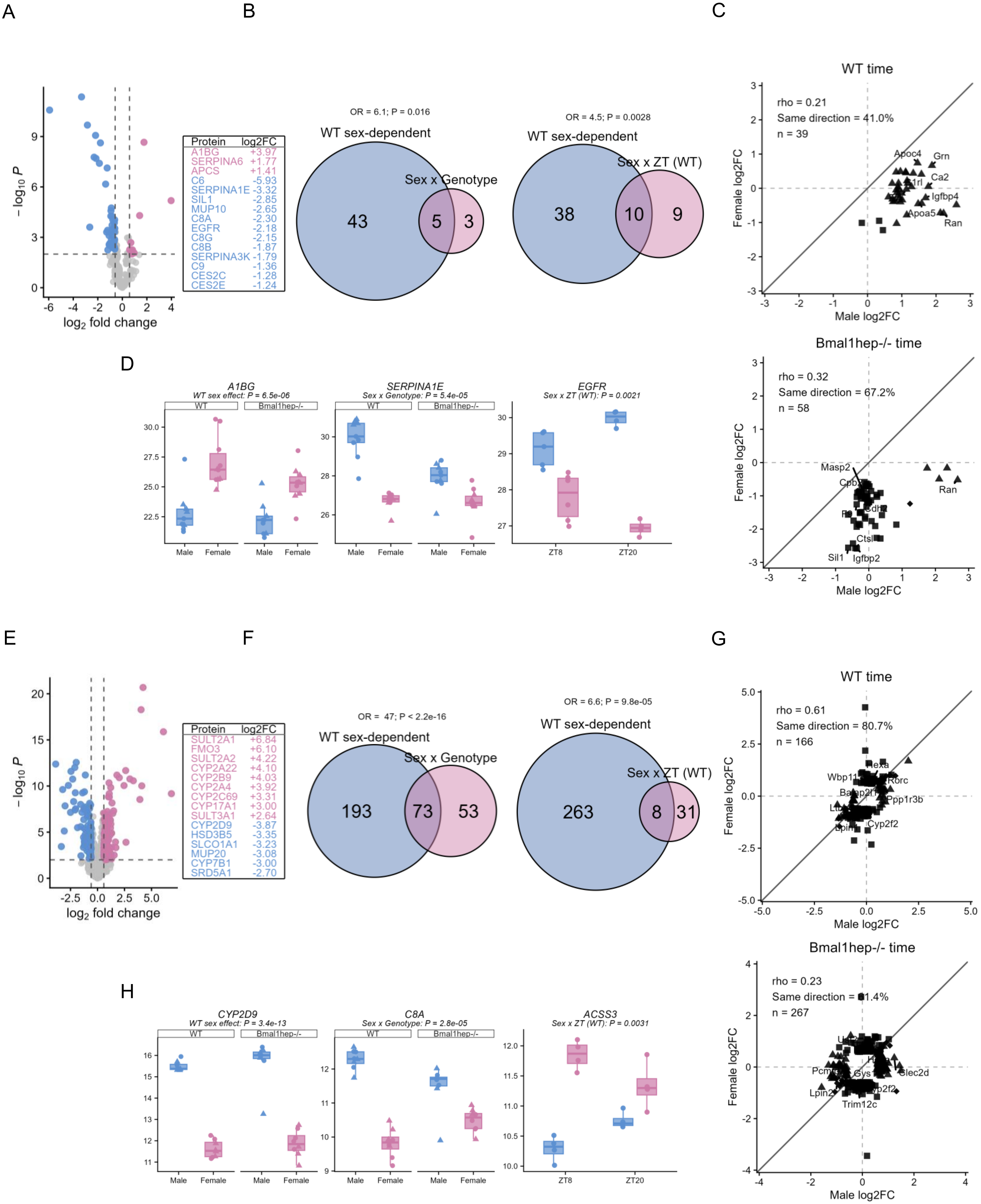



| Protein | log2FC |
|---|---|
| A1BG | +3.97 |
| SERPINA6 | +1.77 |
| APCS | +1.41 |
| C6 | -5.93 |
| SERPINA1E | -3.32 |
| SIL1 | -2.85 |
| MUP10 | -2.65 |
| C8A | -2.30 |
| EGFR | -2.18 |
| C8G | -2.15 |
| C8B | -1.87 |
| SERPINA3K | -1.79 |
| C9 | -1.36 |
| CES2C | -1.28 |
| CES2E | -1.24 |



| Protein | log2FC |
|---|---|
| SULT2A1 | +6.84 |
| FMO3 | +6.10 |
| SULT2A2 | +4.22 |
| CYP2A22 | +4.10 |
| CYP2B9 | +4.03 |
| CYP2A4 | +3.92 |
| CYP2C69 | +3.31 |
| CYP17A1 | +3.00 |
| SULT3A1 | +2.64 |
| CYP2D9 | -3.87 |
| HSD3B5 | -3.35 |
| SLCO1A1 | -3.23 |
| MUP20 | -3.08 |
| CYP7B1 | -3.00 |
| SRD5A1 | -2.70 |

#### Figure S5: Sexual Dimorphism Across Distinct Modes of Secretory Output

(A, E) Volcano plots of sex-differences in WT mice along with table of top 15 proteins by log2FC in TurboID (A) and sEVs (E). Venn diagram depicting number of sex-by-genotype (left) and sex-by-time (right) interaction effects in TurboID (B) and sEVs (F). (C, G) Scatterplots showing correlation (spearman rho) of proteins either significant in males or females plotted by temporal log2FC in females on y-axis and males on x-axis in WT (top) and $Bmal1^{hep-/-}$(bottom) in TurboID (C) and sEVs (G). (D, H) Representative plots of sex-dependent proteins in TurboID (D) and sEVs (H). Statistical results are reported as either sex-by-time or sex-by-genotype interactions ($P < 0.01$, $log2FC > 0.585$). Overlap between WT sex-dependent proteins and those exhibiting a sex-by-genotype or sex-by-time interaction was assessed by a Fisher’s exact test with odd ratio and P value reported.

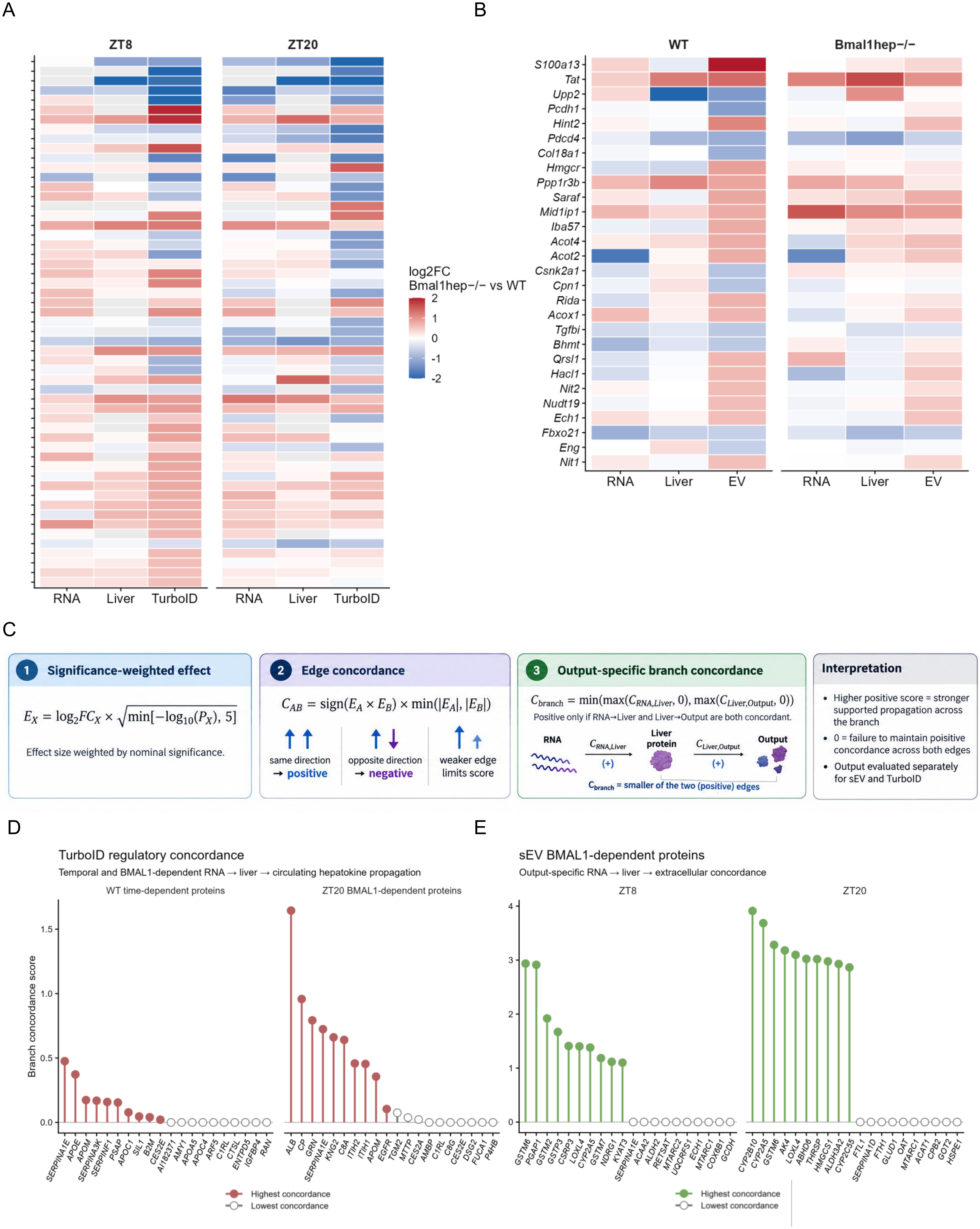

A
ZT8
ZT20
RNA
Liver
TurboID
RNA
Liver
TurboID
log2FC
Bmal1hep−/− vs WT
2
1
0
-1
-2
B
WT
Bmal1hep−/−
S100a13
Tat
Upp2
Pcdh1
Hint2
Pdcd4
Col18a1
Hmgcr
Ppp1r3b
Saraf
Mid1ip1
Iba57
Acot4
Acot2
Csnk2a1
Cpn1
Rida
Acox1
Tgfbi
Bhmt
Qrsl1
Hacl1
Nit2
Nudt19
Ech1
Fbxo21
Eng
Nit1
RNA
Liver
EV
RNA
Liver
EV
C
1 Significance-weighted effect
$E_X = \log_2 FC_X \times \sqrt{\min[-\log_{10}(P_X), 5]}$
Effect size weighted by nominal significance.
2 Edge concordance
$C_{AB} = \text{sign}(E_A \times E_B) \times \min(|E_A|, |E_B|)$
same direction → positive
opposite direction → negative
weaker edge limits score
3 Output-specific branch concordance
$C_{branch} = \min(\max(C_{RNA,Liver}, 0), \max(C_{Liver,Output}, 0))$
Positive only if RNA→Liver and Liver→Output are both concordant.
RNA
$C_{RNA,Liver}$
(+)
Liver protein
$C_{Liver,Output}$
(+)
Output
$C_{branch}$ = smaller of the two (positive) edges
Interpretation
• Higher positive score = stronger supported propagation across the branch
• 0 = failure to maintain poisitive concordance across both edges
• Output evaluated separately for sEV and TurboID
D
TurboID regulatory concordance
Temporal and BMAL1-dependent RNA → liver → circulating hepatokine propagation
WT time-dependent proteins
ZT20 BMAL1-dependent proteins
Branch concordance score
1.5
1.0
0.5
0.0
SERPINA1E
APOE
APOM
SERPINA3K
SERPINF1
PSAP
APOC1
SIL1
B2M
CES2E
AI182371
AMY1
APOA5
APOC4
ARF5
C1RL
CTSL
ENTPD5
IGFBP4
RAN
ALB
CP
GRN
SERPINA1E
KNG2
C8A
ITIH2
ITIH1
APOM
EGFR
TGM2
MTTP
CES2A
AMBP
C1RL
C8G
CES2E
DSG2
FUCA1
P4HB
Highest concordance
Lowest concordance
E
sEV BMAL1-dependent proteins
Output-specific RNA → liver → extracellular concordance
ZT8
ZT20
4
3
2
1
0
GSTM6
PGAP1
GSTM2
GSTP3
CSRP3
LOXL4
CYP2A5
GSTM7
NDRG1
KYAT3
SERPINA1E
ACAA2
ALDH2
RETSAT
MTARC2
UQCRFS1
ECH1
MTARC1
COX6B1
GCDH
CYP2B10
CYP2A5
GSTM6
AK4
LOXL4
ABHD6
THRSP
HMGCS1
ALDH3A2
CYP2C55
FTL1
SERPINA1D
FTH1
GLUD1
OAT
MTARC1
ACAT1
CPB2
GOT2
HSPE1
Highest concordance
Lowest concordance

### Figure S6: Integration of Biological Layers Reveals Differential Concordance Across Time and Genotype

(A) Heatmap of the BMAL1-dependent circulating hepatokines at ZT8 (left) and ZT20 (right) across all three biological layers. (B) Heatmaps of time-dependent proteins in sEV cargo across all three biological layers in WT (left) and $Bmal1^{hep-/-}$ (right). (C) Outline for the concordance scoring framework describing the calculation of concordance. (D) Highest and lowest ranking concordance scores of temporally regulated circulating hepatokines in WT(left) and similarly, of BMAL1-dependent circulating hepatokines at ZT20. (E) Ten highest and lowest concordance scores of the BMAL1-dependent sEV cargo proteins at ZT8 (left) and ZT20 (right).

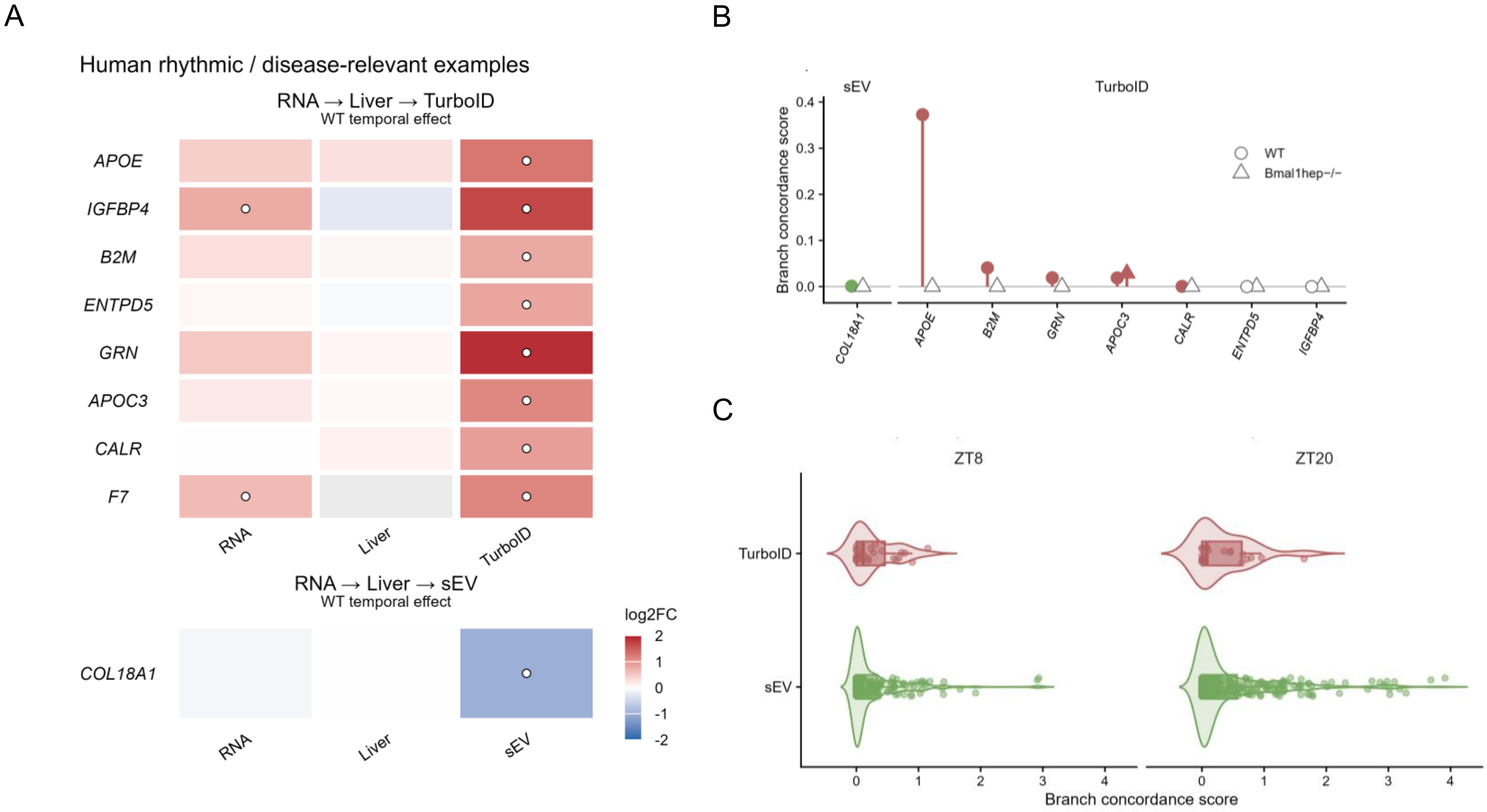


A
Human rhythmic / disease-relevant examples
RNA → Liver → TurboID
WT temporal effect
APOE
IGFBP4
B2M
ENTPD5
GRN
APOC3
CALR
F7
RNA
Liver
TurboID
RNA → Liver → sEV
WT temporal effect
COL18A1
RNA
Liver
sEV
log2FC
2
1
0
-1
-2
B
sEV
TurboID
Branch concordance score
0.4
0.3
0.2
0.1
0.0
WT
Bmal1hep−/−
COL18A1
APOE
B2M
GRN
APOC3
CALR
ENTPD5
IGFBP4
C
ZT8
ZT20
TurboID
sEV
0 1 2 3 4
0 1 2 3 4
Branch concordance score

### Figure S7: Conserved Rhythmic Hepatokines Across Regulatory Layers

(A) Heatmap of the nine conserved hepatokines across each regulatory layer from RNA to liver protein for circulating hepatokines (top) and sEVs (bottom). Red indicates an increase in log2FC at ZT20, and blue is an increased log2FC at ZT8 in WT mice. White dots indicate genes/proteins which reach statistical significance in that layer in WT temporal contrast by limma ($P < 0.01$, log2FC $> 0.585$). (B) Temporal concordance scores of the conserved hepatokines in WT and $Bmal1^{hep-/-}$. (C) Violin plots of the concordance score for all BMAL1-dependent proteins ($P < 0.01$, log2FC $> 0.585$) in TurboID-circulating hepatokines (top) and sEV proteins (bottom) at ZT8 and ZT20.
